# Barnacle shell formation protein bsf exhibits self-healing and calcium and chitin binding capacity, as revealed by computational modeling and molecular dynamics simulations

**DOI:** 10.64898/2026.12.13.765107

**Authors:** Daniela Agne, Sara Kuwar, Gary H. Dickinson, Joseph L. Baker

## Abstract

Barnacle colonization of submerged anthropogenic surfaces has worldwide consequences, including increased maintenance costs, fuel consumption, and carbon dioxide pollution. Barnacle persistence in high-energy, wave-swept regions is partly due to their structurally robust shells. *Amphibalanus amphitrite*, a common acorn barnacle, has shells composed of alternating layers of calcium carbonate (calcite) and chitin. These layers are connected by silk-like fibers encoded by the recently discovered barnacle shell formation gene, bsf. While the bsf protein structure is known to organize into two fourteen-stranded beta sheets connected by disordered linkers, its atomistic dynamics remain unexplored. In this study, we used a combination of AlphaFold3 protein modeling and all-atom molecular dynamics (MD) simulations with AMBER to investigate bsf structure and dynamics, as well as its interactions with calcium and chitin. We used steered MD (sMD) to test bsf protein durability under external force, and we assessed its ability to return to its initial conformation after the force was released. We observed that calcium ions frequently interact with an aspartate-rich region of bsf, and that chitin interacts predominantly with the disordered linkers, but also with other regions of bsf. sMD simulations showed hydrogen-bond rupture as the bsf beta sheets separated. When the force was released, however, bsf returned toward its original state while reforming hydrogen bonds, demonstrating its capacity for self-healing. This work represents the first study of bsf dynamics and provides new insights into its interactions with barnacle shell components beyond what experimental and AI-based protein modeling tools alone can provide.

**Highlights:**

- The bsf protein remains highly stable over microsecond-scale MD simulations.
- Bsf binds calcium ions and chitin molecules in different regions of the protein.
- After bsf deformation under force, hydrogen bond reformation drives “self-healing.”

## 1. Introduction

Unique to crustaceans in their sessile lifestyle, barnacles begin their hatched life as free-swimming planktonic larvae. After a few weeks of feeding, growing, and molting, these nauplius larvae transform into non-feeding cyprids, which then locate a place to settle permanently, adhering to a surface and growing a tough, calcified shell (Anderson 1993). The mechanisms that enable barnacle biomineralization remain understudied, despite the major worldwide consequences of their settlement on anthropogenic substrates (biofouling). For example, barnacle biofouling reduces ship and power plant efficiency, and increases maintenance costs fuel consumption, and carbon dioxide emissions (M. E. Callow and Callow 2002; J. A. Callow and Callow 2011; Ali et al. 2024; Nurhalimi et al. 2025; Degiuli et al. 2025; Kim and Ozyurt 2025). Understanding barnacle biomineralization is crucial to developing targeted biofouling mitigation strategies.

The acorn barnacle *Amphibalanus amphitrite*, is a common species of barnacle found in tropical and subtropical waters throughout the globe (Chen et al. 2014). Their tolerance for lab conditions, fast reproduction rate, and vast genomic library make them a model organism for biofouling studies. *A. amphitrite* shells are composed of a series of six parietal plates surrounding the barnacle body, forming a conical shape atop a single, mineralized base plate (Shaw et al. 2024). The junction between the parietal and base plates is where barnacle cement is released and travels through gaps to spread out beneath the base plate, forming an extremely thin layer of adhesive glue that is nearly impossible to fully remove once hardened (Dickinson et al. 2009). Currently, the available methods of barnacle removal include using chemical dissolving agents, high-pressure water jets, and manual scraping or scrubbing. However, these methods pose serious limitations, including being labor-intensive, causing water pollution and equipment corrosion, and often resulting in leftover shell and adhesion residue (Li et al. 2020). Thus, developing more efficient management and removal strategies is of interest to the scientific community and maritime industry.

In order to inform a more complete understanding of barnacle shell formation at a molecular scale, investigation of the biomaterial properties of barnacles is of great importance. *A. amphitrite* shells are composed of alternating layers of calcite and chitin, held together by silk-like fibers, which are encoded by the newly-identified barnacle shell formation (*bsf*) gene (Han et al. 2024; Barnes et al. 1976). The mineralized portion is composed of irregular, micron-scale, calcite crystallites (Khalifa et al. 2011; Lewis et al. 2014; Nardone et al. 2018), presumably bound together by bsf protein fibers (Han et al. 2024). The functionality of *bsf* is believed to be the result of motif duplication (Han et al. 2024). Due to its structural role in the barnacle shell, bsf was chosen as a target protein system to model in this study.

Based on the recent work of Han et al., which incorporated the use of AlphaFold2 for protein structure prediction, it was proposed that bsf contains two types of protein domains: highly structured beta-sheet regions and disordered linker regions (Han et al. 2024). The beta-sheet regions are composed of seven repeating motifs, each containing an amino acid sequence that folds into four antiparallel β-sheet structures. Linker sequences, which range from less than five to over 50 amino acids long, sit between each motif and at the N- and C-terminal ends of the polypeptide chain (Han et al. 2024).

While the bsf structure has been previously elucidated from the modeling work of Han et al. (Han et al. 2024), several important questions about bsf’s dynamics and interactions with other important components of the barnacle shell environment remain unanswered. In particular, there is no dynamical information at the molecular level that provides an understanding of the structural stability of the bsf protein, or how bsf interacts with the calcite lattice or chitin, which are two major components of the barnacle shell. Therefore, in order to provide insight into these questions, in this work we have used the molecular dynamics (MD) simulation method to explore bsf stability and interactions with calcium ions and chitin.

The MD approach has been used successfully to explore molecular properties of several barnacle cement proteins. For example, Kumar et al. carried out MD simulations to investigate the MrCP20 barnacle cement protein from *Megabalanus rosa*, and studied its interactions with calcium carbonate in both its ionic state and with a model calcite lattice (Kumar et al. 2020). Yin et al. used MD simulations to measure the structural stability of the 36-KD protein and Mrcp-100K, and studied how hydrogen bonds impact their ability to maintain attachment to a model graphite substrate (Yin et al. 2005). Additionally, Assadizadeh et al. studied the AaCP19k and AaCP20k-1 cement proteins from *Amphibalanus amphitrite* using a combination of Alphafold2 structural modeling and molecular docking calculations in order to study the formation of oligomers of these proteins (Assadizadeh et al. 2023).

This study, however, is the first to apply MD to the bsf protein, investigating its dynamics and interactions with calcium and chitin. Specifically, we have employed a combination of AlphaFold3-based modeling, classical molecular dynamics simulations, and steered molecular dynamics simulations to explore bsf stability under mechanical stress, as well as its interactions with calcium and chitin. In this work we discover that the beta sheet layers of bsf are highly stable while the disordered linker regions display larger degrees of mobility. We also find that calcium ions preferentially interact with aspartic acid and glutamic acid residues in the bsf structure, while chitin can interact with a variety of regions of the bsf protein, but predominantly with the disordered linkers. Finally, under mechanical stress we discover that bsf is considerably resilient to deformation of its structure when the beta sheet layers are pulled apart. However, when the stress is removed, the layers recombine into a structure that resembles the protein’s initial conformation. This suggests that bsf might exhibit “self-healing” properties. Overall, our computational approach provides molecular-scale dynamical insights into the bsf protein that experimental methods alone cannot access.

## 2. Methods

### 2.1. Modeling of initial systems

#### 2.1.1 bsf protein design with AlphaFold3

Because no experimentally determined structures of the bsf protein are currently available (e.g., X-ray crystallographic models), we generated a three-dimensional model of the bsf protein *in silico* using the bsf primary amino acid sequence reported by Han et al. (Han et al. 2024). Specifically, we used the AlphaFold3 web server (Abramson et al. 2024) to predict the system’s structure, following Han et al., who previously used AlphaFold2 for bsf structure prediction (Han et al. 2024). To ensure we comprehensively sampled protein structures and understood the importance of different regions of the amino acid sequence, we modeled the full-length bsf protein, including all beta-strand motifs and the disordered linker regions. Additionally, we investigated the structure of a smaller subregion of the full bsf protein, consisting of motifs 1 and 2 only. For structural predictions, we selected the top-ranked AlphaFold3 model, based on the highest pLDDT score, for subsequent analysis and simulation.

#### 2.1.2 Inclusion of calcium ions

To investigate calcium ion interactions with bsf, we used two approaches. First, in order to generate models of bsf with calcium initially bound to the protein, we submitted the complete sequence of the bsf protein to AlphaFold3, along with a request for varying quantities of calcium ions. Predictions were conducted with one, five, ten, fifteen, twenty, and thirty calcium ions. Second, we produced models in which calcium ions were initially unbound from the bsf protein. We accomplished this using the AmberTools (Case et al. 2023) program tLeap, as described below in section 2.2.1.

#### 2.1.3 Inclusion of chitin

To embed chitin in the system, we used the program Packmol (Martínez et al. 2009). We obtained the initial chitin coordinates from the Gylcam website (Grant et al. 2026). The chosen chitin model included 10 N-acetyl-D-glucosamine monomers. A single chitin molecule was placed near the bsf protein by first centering the bsf protein at the origin, and then allowing Packmol to place the chitin molecule randomly within a radius of 75 angstroms from the bsf protein. We generated one starting configuration for chitin around the bsf protein using this approach. We saved this configuration as a PDB file and used it for subsequent parameterization with tLeap, as described in section 2.2.1.

### 2.2 All-atom molecular dynamics simulations

#### 2.2.1 Parameterization of protein systems

We used the Amber24/AmberTools suite of software (Case et al. 2023, 2025) to prepare and simulate all systems in this study. All protein systems were solvated in an octahedral shell of OPC water (Izadi et al. 2014) molecules using tLeap (aside from simulations including chitin, which used TIP3P water (Jorgensen et al. 1983) as described below). The two-motif system used a 12 Å water buffer between the protein and the octahedron edge. Simulations of the full bsf structure used a 14 Å buffer distance to the edge of the octahedron. In simulations including chitin, a 12 Å buffer was used. In all cases, the buffer size was chosen to prevent the protein from self-interacting across the periodic boundary. The FF19SB (Tian et al. 2020) force field was applied for all protein atoms due to its compatibility with the OPC water model (FF14SB (Maier et al. 2015) was used for the protein in the chitin systems, as described below). Calcium ions were modeled using the Joung and Cheatham (Joung and Cheatham 2008) parameters. Hydrogen mass repartitioning (HMR) was used to extend the MD timestep from 2 fs to 4 fs (Hopkins et al. 2015). In simulations including chitin, the chitin molecule was modeled using the GLYCAM_06j-1 force field (Kirschner et al. 2008). Additionally, in simulations containing chitin, due to the overall larger system size, the water model was switched to the three-point water model, TIP3P (Jorgensen et al. 1983), in order to reduce the total number of atoms in the simulation compared to using OPC, which is a 4-point water model (Izadi et al. 2014). Correspondingly, the protein force field was switched to FF14SB (Maier et al. 2015) for proper compatibility with the TIP3P water model.

#### 2.2.2 Minimization protocol

In the energy minimization stage, alpha carbons were restrained using a 10 kcal/mol/Å^2^ restraint weight, and an interaction cutoff distance of 8 Å was applied. The system underwent 5,000 minimization cycles, including 2,500 steepest descent and 2,500 conjugate gradient steps. Energy outputs were printed to the log file every 100 steps. Each system was minimized using pmemd (the CPU version of AMBER). All remaining simulation stages (e.g., heating, equilibration, production, and steered molecular dynamics) were performed using the GPU version of AMBER, pmemd.cuda, as described below.

#### 2.2.3 Heating protocol

After minimization, the system temperature was raised from 100K to 300K while holding the volume constant to slowly increase the system’s overall kinetic energy. For temperature regulation, we used a Langevin thermostat (Loncharich et al. 1992) with a collision frequency of 1 ps^-1^. We also restrained alpha carbons with a 10 kcal/mol/Å2 restraint weight in all simulations except those including chitin. In simulations including chitin, we applied no restraints to the protein during the heating phase to allow the protein and chitin atoms to relax simultaneously. We heated all systems over 1 ns using a 4 fs timestep. To calculate long-range electrostatic forces, we used the Particle Mesh Ewald method with an 8 Å interaction cutoff (Salomon-Ferrer et al. 2013).

#### 2.2.4 Equilibration protocol

During the equilibration stage, all systems, excluding those containing chitin, were allowed to equilibrate at the target temperature, while the protein backbone was held stable through five phases of decreasing alpha carbon restraints (10, 5, 2.5, 1.25, and 0.625 kcal/mol/Å^2^). Each phase ran for 1 ns with a 4 fs time step. We equilibrated the system in the NPT ensemble at 1 bar and 300 K, regulating pressure with the Monte Carlo barostat algorithm (Åqvist et al. 2004). For simulations that included chitin, we started production simulations directly from the end of the heating stage, as our non-chitin simulations showed that the high degree of bsf RMSD stability did not require an additional restrained equilibration stage (see Fig. 1D).

**Figure 1.**
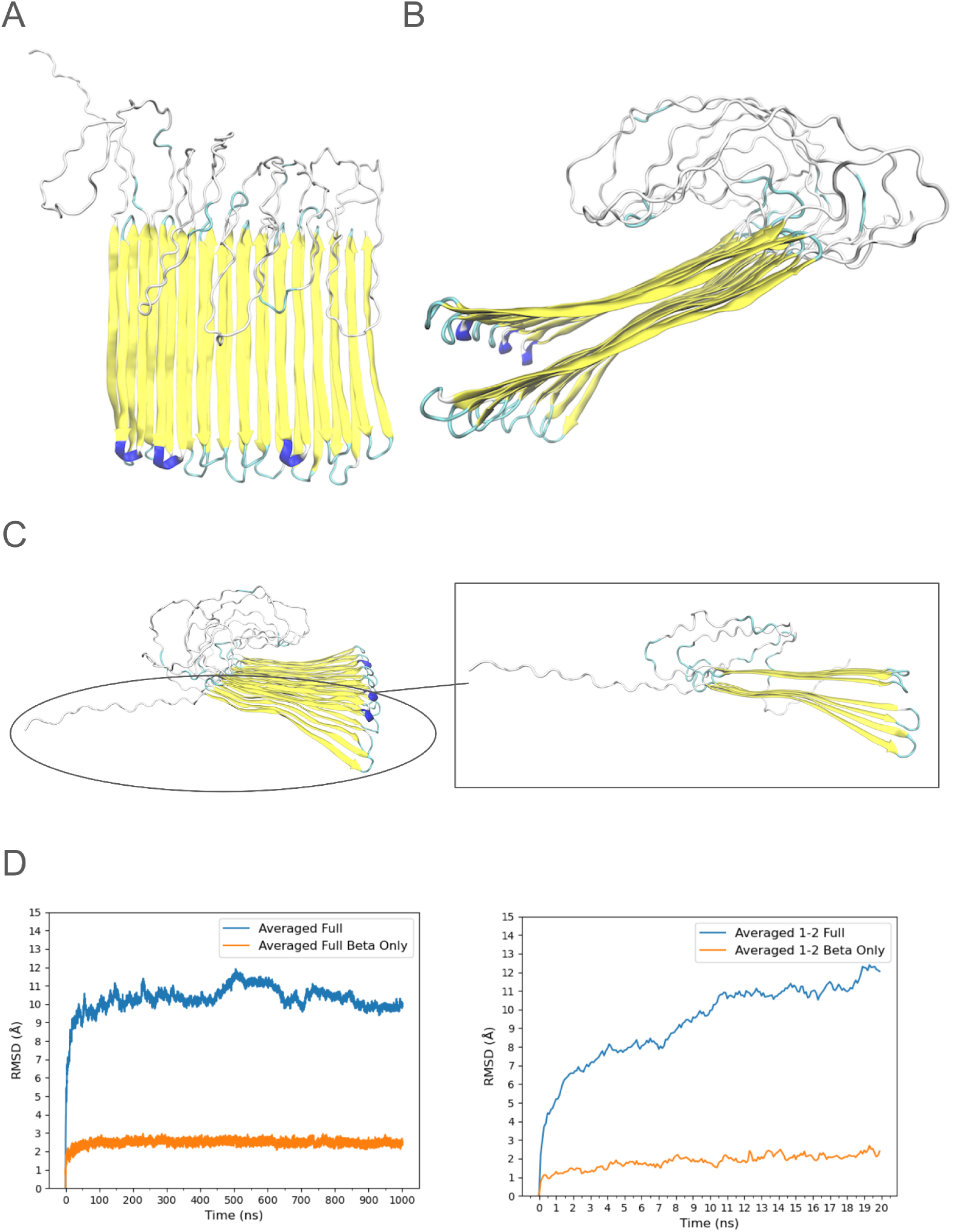
Structural stability of the beta sheet regions of bsf. (A) and (B) depict alternative views of the bsf protein as modeled with AlphaFold3. Yellow arrows represent beta-strands which form the core of bsf. Short hairpin loops connect between beta strands at one end of bsf, while long unstructured linker regions connect between beta strands at the other end of bsf. (C) A hierarchical view showing the relationship between the full bsf structure (left) and just two of the beta strand motifs (right). The two motifs pictured on the right are motifs 1-2 and were independently folded by AlphaFold3, as described in the Methods section. (D) The root mean square deviation (RMSD) of the bsf protein structure was calculated based on the alpha carbon coordinates. The left panel represents the average RMSD over three 1-microsecond trajectories of bsf for only the beta sheet regions of bsf (orange) and for the entire bsf structure, including the unstructured linker regions (blue). In the right-hand panel, the same average RMSD calculation is shown for the simulation consisting of just motifs 1-2.

#### 2.2.5 Production protocol

In the production stage, we released all restraints on the alpha carbons and allowed the systems to run for the lengths specified in Table 1. All simulations used a 4 fs timestep for production. In total, across all production simulations, we accumulated more than 30 microseconds of data for the bsf proteins. The reference temperature and constant pressure remained the same as in the previous equilibration stage.

**Table 1.** List of simulations carried out. This table provides a descriptive list of the MD simulations reported in this work, including their duration, simulation type (e.g., equilibrium conditions, steered molecular dynamics, or post-steered molecular dynamics), the number of each type, and comments on the solution environment for each simulation.

| **Name** | **Length** | **Type** | **Number of simulations** | **Type of solution** |
|---|---|---|---|---|
| Motifs 1 & 2 only equilibrium | 20 ns | Equilibrium | 3 | Aqueous |
| Full bsf protein equilibrium | 1 µs | Equilibrium | 3 | Aqueous |
|  | 1 µs | Equilibrium | 3 | 10 Bound Calcium |
|  | 1 µs | Equilibrium | 12 (3 for each condition) | 15,20,50 Bath Calcium |
|  | 200 ns | Equilibrium | 10 | Chitin |
| Full bsf protein hairpin pull (1 A/ns pulling speed) | 100 ns | SMD | 10 | Aqueous |
| Full bsf protein reform simulations | 1 µs | Post-SMD | 4 | Aqueous |

#### 2.2.6 Steered molecular dynamics protocol

To test the structural integrity of bsf under external forces, we used steered molecular dynamics (SMD) (Izrailev et al. 1999; Isralewitz, Gao, et al. 2001; Isralewitz, Baudry, et al. 2001; Gao et al. 2002). To carry out simulations of constant velocity stretching, we increased the distance between atoms in the top and bottom layers of the full bsf protein systems’ beta sheet. The top and bottom beta sheet layers of bsf were pulled apart from one another by 100 Å at a constant pulling velocity of 1 Å/ns. The pulling spring force constant was 10 kcal/mol/Å^2^. The steered MD timestep was maintained at 4 fs. The simulations were carried out at the same constant pressure and temperature as the production stage. Starting coordinates for steered MD runs were taken from the final coordinates at the end of the equilibrium stage of the simulation.

Finally, to test whether the protein system could return to its original conformation after SMD deformation, the final form of the full bsf protein was put back into a production simulation with all external forces removed. The simulation was run for 250,000,000 steps (1 microsecond). All reforming simulations started from the end of the same steered MD simulation (run 1).

### 2.3 Analysis of the simulations

We analyzed the protein trajectories using Visual Molecular Dynamics (VMD) (Humphrey et al. 1996) and the AMBERTools programs cpptraj and pytraj (Case et al. 2023). We accessed all tools through our web-based cluster interface, which runs on the Open OnDemand Web Software (Hudak et al. 2018).

## 3. Results and Discussion

Barnacles are a major contributor to marine biofouling. Their rapid colonization of submerged surfaces, such as ship hulls and nuclear plant pipes, leads to increased maintenance costs, fuel consumption, and carbon dioxide pollution (Holm 2012; Chang et al. 2024). Furthermore, the battle against barnacle biofouling persists even after the organism’s death. Remaining firmly adhered to surfaces, empty barnacle shells continue to obstruct water flow, degrade structural integrity, and provide living spaces for more biofouling organisms, such as algae, to thrive (Chang et al. 2024; Hawkins 1981). Thus, investigating the mechanical properties of barnacle shells remains a priority for developing more effective management and removal strategies, while also potentially providing insights into biomaterial development (Min et al. 2025). In this study, we employed all-atom molecular dynamics simulations to elucidate the structural stability of bsf at the molecular scale, and to characterize its interactions with calcium and chitin, which would be present within the biomineralized matrix.

### 3.1 AlphaFold3 predicted structures of the bsf protein show two 14-stranded beta sheet layers

Starting from the bsf protein amino acid sequence, AlphaFold3 (AF3) was used to generate the three-dimensional structure of the bsf protein, resulting in a fold similar to that reported in (Han et al. 2024). Our current structure and the previously reported structure both show that bsf is made up of seven motifs, each containing sequences for four beta strands, which aligns with the previously reported AlphaFold2 predictions which also featured two, 14-stranded beta-sheet layers joined by disordered linkers (Han et al. 2024) (Fig. 1 and Fig. S1). These motifs are connected by disordered linkers of 20 to 51 amino acids. When motifs are fully assembled, the bsf structure consists of two stacked beta sheets, each consisting of 14 beta strands. We also provided AF3 with the primary sequence for motifs 1 and 2 along with the N-terminal sequence and the linker joining those motifs in order to determine the three-dimensional structure of this subregion of bsf. We observed that the subregion’s characteristics mirror those of the full bsf protein, with distinct beta-sheet layering and disordered linker regions. The most predominant secondary structure type observed in the bsf protein is beta sheets, and there is no observable alpha-helical content in the protein. The distance between layers is approximately two angstroms.

### 3.2 Molecular dynamics simulations of the bsf protein and 2-motif subregion demonstrate a high degree of protein stability under equilibrium conditions

While the AF3 static models have established the fold for the bsf protein, the molecular-scale dynamics of bsf have remained unexplored. We initiated molecular dynamics simulations from the full bsf protein structure and the 2-motif structure and calculated the root-mean-square deviation (RMSD) over time to assess their stability. The RMSD calculations were performed in two different ways: (1) we calculated the RMSD of the full bsf protein, including every alpha carbon in the system, and (2) we calculated the RMSD of only a subset of the alpha carbons in the full bsf protein which consisted of those in the beta-strand regions of the protein (e.g., excluding the linker regions and the termini). For each RMSD calculation, we aligned trajectory frames to the initial frame of the respective simulation. By comparing the two types of RMSD plots, we observe that the RMSD values are much higher (indicating greater stability) when including the flexible disordered linkers, while the RMSD is much lower when calculating it with only the beta sheet regions of the full bsf protein and the of the 2-motif structure (Figure 1D and Figure S2, S3).

Across three 1 microsecond trajectories, we found that bsf demonstrated remarkable global stability: the beta-sheet cores retained their secondary structure with a C-alpha RMSD of 2-3 angstroms. By contrast, when the disordered linkers are included in the RMSD calculation, we find that the total C-alpha RMSD rises to 10-12 angstroms, revealing that the global bsf protein flexibility is heavily dominated by motions in the disordered linker region. This partitioning of the dynamics (a rigid beta-sheet scaffold coupled to flexible disordered regions) mirrors the structural features observed in other highly resilient biomaterials, such as load-bearing spider silks (Nova et al. 2010; Giesa et al. 2016). Thus, we find that bsf is organized into two distinct dynamic domains: a highly stable beta-sheet platform and a flexible loop domain.

To determine whether this structural stability is a property of the individual motifs of bsf, we also simulated a truncated construct consisting of just motifs 1 and 2 of the protein along with the corresponding linker domains. Across three 20 ns trajectories, we observed that the truncated beta-sheet core of this smaller construct also maintained a low structural drift (C-alpha RMSD of just 1-2 angstroms). However, when the disordered linkers were included, the full C-alpha RMSD was approximately 13 angstroms. This suggests that the local beta-sheet stability is a property of the individual pairs of motifs, rather than necessitating the full-length packing of the entire bsf protein. As described below, it is possible that the partitioning of bsf into a highly stable beta-sheet domain and a flexible linker domain leads to a functional specialization, with the disordered linkers engaging preferentially with chitin molecules and the rigid beta-sheet platform primarily coordinating with calcium ions.

### 3.3 Calcium binding on bsf is observed to occur in aspartate- and glutamate-rich zones

Because of the known interactions between bsf and calcite within the barnacle shell, we wanted to identify possible calcium-binding sites on the bsf protein. The AF3 model displays a number of aspartic acid and glutamic acid residues, most of which are organized into highly ordered stripes of charged amino acids on the structure’s surface, including a row consisting of predominantly aspartic acids on the topmost beta-sheet layer (Fig. 2A). The role of aspartates and glutamates in calcium and magnesium binding in marine organisms, including their impact on biomineralization and shell formation have been well documented (Endo et al. 2004; Gotliv et al. 2005; Politi et al. 2007; Lemke et al. 2021). To predict potential calcium-binding interactions, we again used AF3. We generated AF3 predictions with 1, 5, 10, 15, 20, and 30 calcium ions (Fig. 2B and Fig. S4). We found that in the starting AF3 structures, calcium ions are exclusively bound to aspartate residues. The AF3 models with 1 calcium ion did not place calcium within three angstroms of any aspartic or glutamic acid (Table S1), although Fig. 2B shows that calcium is near this region. In the AF3 models including 5 and 10 calcium ions, we did observe that several calcium ions, 4 and 8, respectively (Table S1), were placed within three angstroms of either pairs of aspartic acids or a single aspartic acid. None of the AF3 predictions placed all of the calcium ions precisely within three angstroms of the charged stripe of amino acids observed in Fig. 2A. When we pushed AF3 to place 15, 20, or 30 calcium ions onto the bsf surface, we observed that the physics of calcium placement began to break down (Fig. S4). Specifically, in several instances, AF3 placed calcium ions directly on top of one another, with a high degree of overlap between their van der Waals radii, leading to substantial electrostatic repulsion. Therefore, we did not analyze the specific calcium placements of those models and did not select them for our subsequent MD simulations. Additionally, AF3 also missed interactions with glutamate residues entirely in the predicted interaction sites for the 1, 5 and 10 calcium ion AF3 predictions.

**Figure 2.**
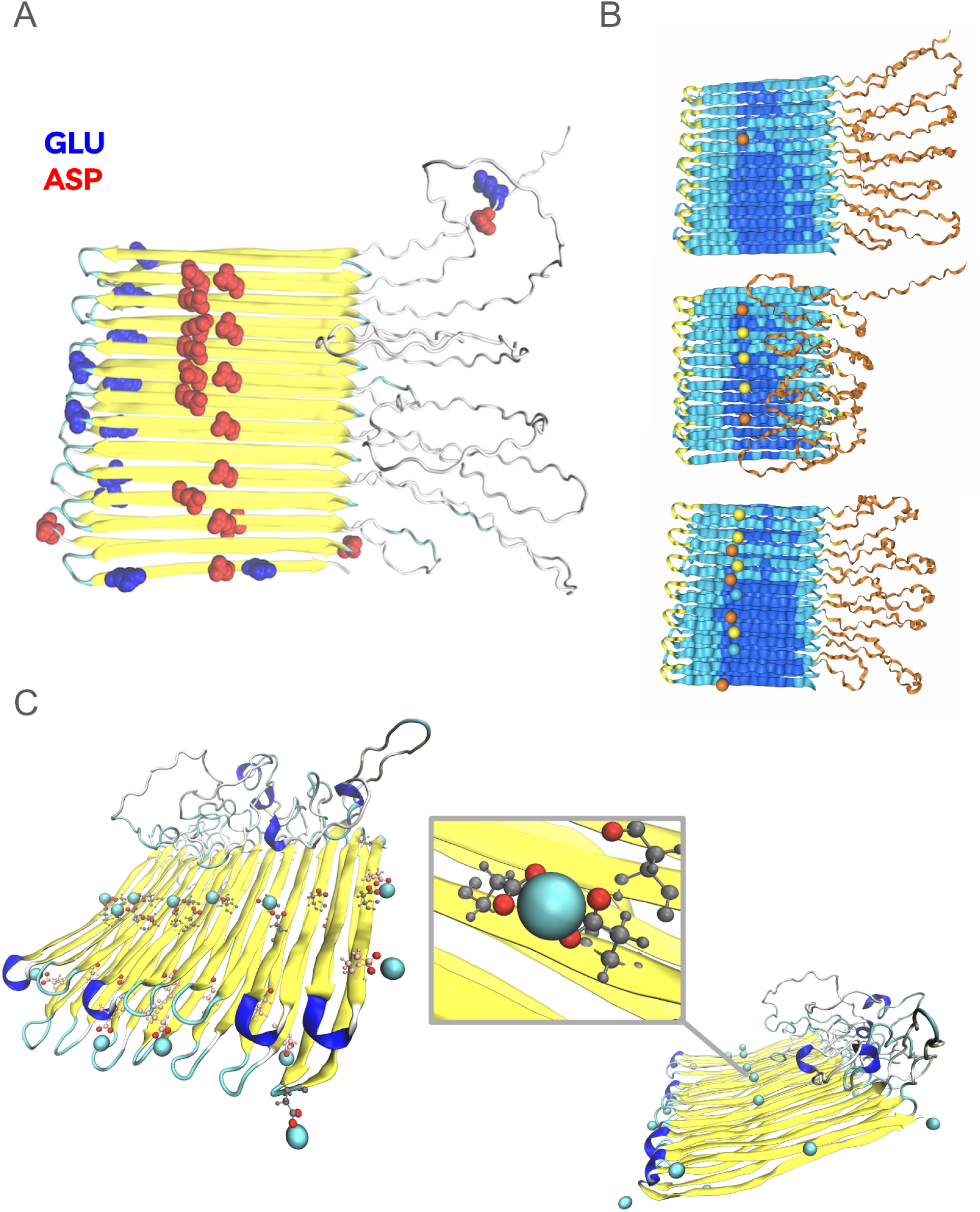
Identification of calcium-binding sites on bsf based on AlphaFold3 predictions and MD simulations. (A) The structural model of bsf is shown with the distribution of amino acids displaying negatively charged side chains depicted using a van der Waals (VDW) representation. Glutamic acid (GLU) residues are shown as blue VDW spheres, and aspartic acid (ASP) residues are shown as red VDW spheres. They reveal a patterned array of charged sites along the beta sheet face of bsf. (B) Predictions of calcium binding sites from AlphaFold3 are shown, with the coloring corresponding to the plDDT score (dark blue: plDDT > 90; cyan: 90 > plDDT > 70; yellow: 70 > plDDT > 50; orange: plDDT < 50). Models with 1, 5, and 10 calcium ions are shown. Models including larger numbers of calcium ions are depicted in Supplemental Figure S4. (C) Shows a snapshot from run 1 that started with 50 calcium ions in solution around bsf before several calcium ions bind to the charged residues on the beta sheet surface of bsf. A zoomed in view of two aspartic acid residues coordinating to a calcium ion are shown to demonstrate the interactions that develop between the negatively charged amino acids and the positively charged calcium ions.

Therefore, as our second approach to investigating calcium/bsf interaction, we turned to all-atom MD simulations, which can shed light beyond the structural models proposed by AF3. The MD simulations achieve this by explicitly including solvent screening and Coulombic electrostatic repulsion between highly charged ions, providing a more robust representation of protein-ion interactions than AF3, especially in the high-number-of-ions limit. In order to accomplish this, we carried out two types of simulations of bsf in the presence of calcium ions: (1) we performed simulations starting from the AF3 model, which included bsf and 10 calcium ions, and (2) we simulated a system in which 15, 20, and 50 calcium ions are initially placed randomly in solution around the bsf protein.

In the first case, we ran two simulations of the AF3 bsf model with 10 calcium ions. We did not simulate the models with 15, 20, or 30 calcium ions because AF3 tends to place them on top of one another. Although we asked AF3 to bind 10 calcium ions to bsf, only 8 calcium ions were placed within three angstroms of the aspartic acids. At the end of our two production simulations of these models, we observed that 10 (run 1) and 10 (run 2) calcium ions were attached to the protein throughout the simulations (Table S2). We also found that calcium binding is preferred with aspartate rather than glutamate residues, as evidenced by comparing the average number of aspartate/Ca^2+^ interactions (8.5 +/- 0.5 for the Asp-Ca^2+^ and XAsp-Ca^2+^ columns of Table S2) to the average number of glutamate/Ca^2+^ interactions (exactly 1 ion in each of the runs across the Glu-Ca^2+^ and XGlu-Ca^2+^ columns of Table S2).

Our simulations of bsf in a calcium bath demonstrated spontaneous binding of calcium ions to amino acids on the surface of the bsf protein (Table S3). In this case, we ran three simulations with 15, 20, and 50 calcium ions. We ran each simulation for 1 microsecond. We observed that in the simulations with 15 calcium ions that 10 (run 1), 11 (run 2) and 11 (run 3) calciums in each simulation ended up bound to bsf. In simulations that included 20 calcium ions in solution we observed 9 (run 1), 11 (run2) and 13 (run 3) calcium ions bound to bsf by the end of the three simulations. In simulations that included 50 calcium ions, we observed that 16 (run 1), 16 (run 2) and 15 (run 3) calcium ions were bound to bsf by the end of the three simulations. In each case, zero calcium ions were initially bound to the bsf protein. The modes of binding observed included instances in which calcium ions interacted with a single aspartic acid or glutamic acid, multiple aspartic or glutamic acids, and some cases in which calcium ions interacted with both an aspartic and a glutamic acid simultaneously (which was observed to occur on a single beta strand and/or with the sole pair of aspartic and glutamic acid residues found in the disordered linker region)(Fig. 2A). However, the dominant binding mode observed was calcium ions interacting with multiple aspartic acids.

In our MD free calcium ions “bath” simulations, the calcium ions were spontaneously recruited to the surface, with an average of 15.7 +/- 0.5 bound ions in the 50 calcium simulations. We also found that 50% percent of all bound calcium ions across all simulations (58%, 42% and 51% in the 15, 20 and 50 calcium simulations, respectively) participated in interactions with multiple bsf acidic residues simultaneously. We analyzed the data from the 50-calcium-ion simulations in more detail because they included the largest number of potential ions that could bind. We found that the single-aspartate coordination averaged to exactly 3 ions per run, and the single-glutamate coordination averaged to 4.7 +/- 0.5 ions per run. Also, in the 50 calcium ion simulations, for those calcium ions that interacted with more than one acidic amino acid at a time, we observed multi-aspartate coordination (averaging 4.7 +/- 0.5 ions per run), and mixed carboxylate (Asp and Glu) coordination (averaging 2.7 +/- 0.5 ions per run) were observed at a higher level than multi-glutamate coordination (averaging 0.7 +/- 0.5 ions per run). When grouping the calcium ion interactions into those that exclusively involve aspartate or glutamate residues, regardless of how many at once, we find that the average interactions with aspartate are 7.7 +/- 0.5 ions per run and with glutamate are 5.3 +/- 0.5 ions per run. This demonstrates that the free calcium predominantly interacts with aspartate residues on the surface of bsf, however, both acidic residues participate in calcium ion interaction. The interactions observed suggest that the aspartate-dominated arrangement of charges on the bsf surface could provide a template that could match to the lattice spacings of calcite, and potentially facilitate the biomineralization process.

### 3.4 Chitin/bsf interactions primarily occur in the flexible linker region

While stable, long-lived calcium ion interactions occur predominantly along the beta-sheet domain of the bsf protein, our results demonstrate that chitin binds predominantly in the flexible linker region, suggesting that bsf largely spatially separates calcium-interacting regions from chitin-binding regions across its distinct domains.

To explore initial interactions between bsf and chitin, we performed ten independent simulations using a single chitin decamer. A larger solvent box was used to allow chitin more freedom to move around the bsf protein. Each run started from identical initial coordinates but used different Langevin thermostat random seeds in order to generate distinct trajectories. We found that chitin predominantly binds to the bsf disordered linker region (Fig. 3A, 3D; Fig S5). These regions of the protein are rich in the amino acid Phe, with a smaller number of Tyr and His present (Fig. 3B). Interactions of carbohydrates with aromatic amino acids, for example pi-pi stacking interactions, have been substantiated in the literature as a main mode of protein-carbohydrate interaction (Madland et al. 2021; Mao et al. 2024; Jana et al. 2016; Chávez et al. 2005). We also observe that chitin/bsf interactions are mediated in part by hydrogen bonding between chitin OH groups and bsf protein amino acids (Fig 3C and Fig S6, S7). In Figure 3C the averaged hydrogen-bonding interactions between chitin and bsf are shown across all simulations, separated by when bsf acts as an H-bond donor or as an H-bond acceptor. The raw data used to average each simulation are shown in Fig S6 and S7. The data in Fig 3D and S5 show the normalized frequency of interaction between chitin and bsf in each of the ten simulations. We map these interaction frequencies onto the protein as a color heatmap to highlight regions of bsf where chitin interactions are most prevalent. Additionally, individual histograms show the contact frequency between bsf and chitin for each amino acid in the bsf primary sequence. Across several independent trajectories, we observed that chitin engaged in high-occupancy contacts, sometimes exceeding 90% normalized contact time, although we did not observe that chitin targeted a single region of amino acids. Overall, the data show that chitin, unlike calcium, interacts with the bsf protein across several regions; for example, beyond the primary mode of interaction with the disordered linkers, we also observe simulations in which chitin binds along the loops at the edge of the barnacle sheet. This suggests that bsf can use its disordered linker regions, which are also aromatic-rich, as adaptable domains that can mold themselves to the flexible organic chitin molecular matrix, separate from bsf’s interactions with the calcite lattice. Furthermore, our results suggest that bsf may link the calcite lattice and the organic chitin matrix within the shell environment by using spatially separated calcium-binding and chitin-binding regions.

**Figure 3.**
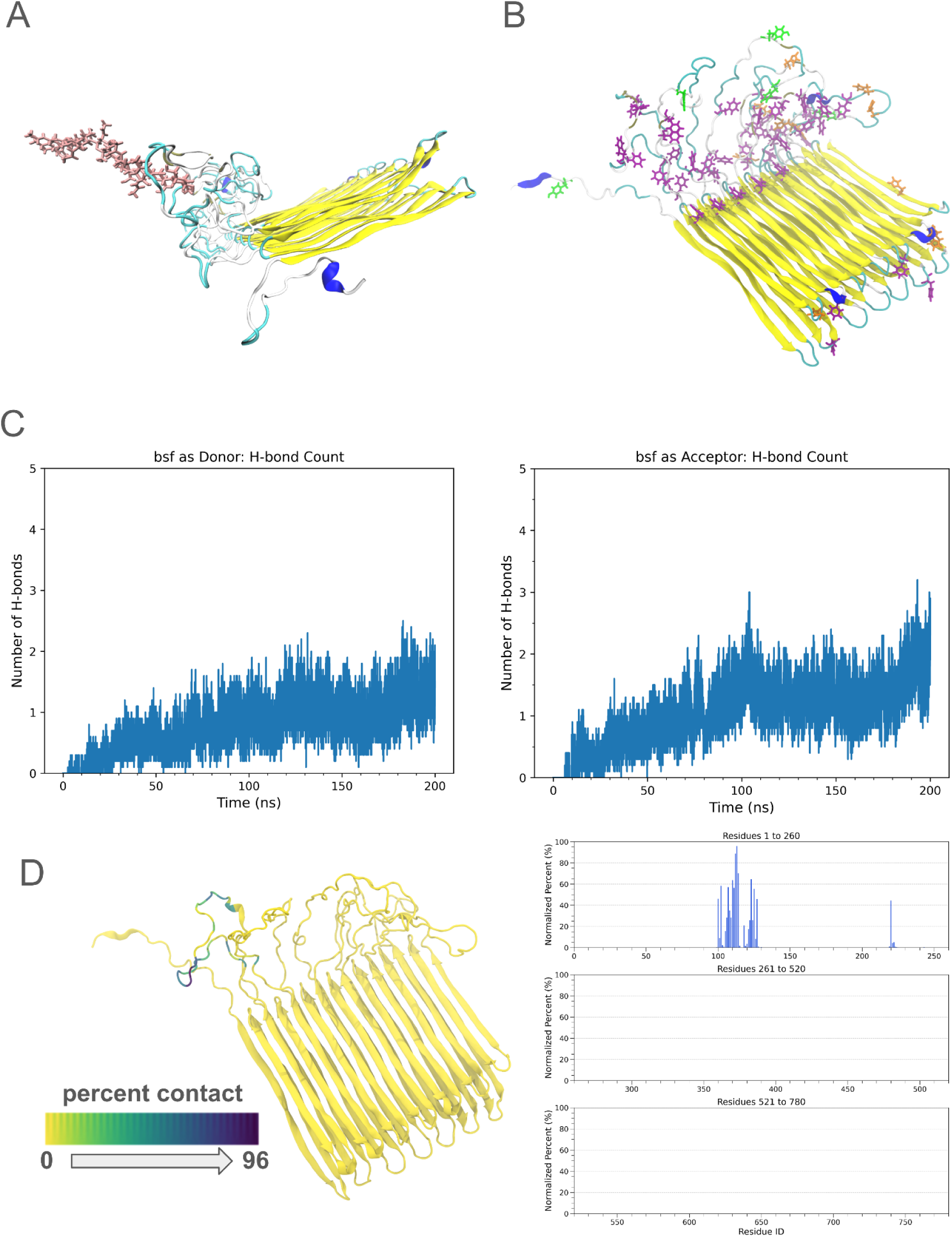
Identification of chitin-binding sites on bsf based on MD simulations. (A) Snapshot of chitin (pink) interacting with the bsf protein. (B) Representative snapshot of bsf highlighting the locations of tyrosine (green), phenylalanine (purple), and histidine (orange) amino acids, which tend to localize within the disordered linker regions. (C) Averaged number of hydrogen bonds formed (using all 10 simulation data sets) over time between bsf and chitin when the protein is acting as the hydrogen bond donor (left panel) and acceptor (right panel). Hydrogen bonds were defined as being present when the donor/acceptor distance is 3.0 angstroms or less, and the donor/acceptor angle is less than 20 degrees and were calculated using VMD H-bonds plugin. (D) Structural mapping of bsf from the chitin binding simulation (run 2) colored by the normalized contact frequency of each residue within chitin (within 3.0 angstroms). The adjacent plots quantify the normalized contact time per bsf residue. Contact frequencies are calculated as the fraction of simulation frames that exhibited contact relative to the total trajectory frames following the initial bsf-chitin binding event within a given simulation.

### 3.5 Steered MD simulations demonstrate barnacle bsf protein strength of interactions and reveal a self-healing mechanism

Steered MD simulations of bsf were carried out using Amber with a pulling speed of 1 A/ns. The system was pulled apart by applying pulling forces on the alpha carbons at the hairpin loops of the upper and lower layers of the barnacle sheets. We ran 10 replicates of the steered MD simulations. As we peeled the two beta-sheet layers of bsf apart at the hairpin tips using SMD, we observed several force peaks corresponding to stepwise reductions in the number of hydrogen-bond interactions between the two bsf layers. Specifically, in Figure 4 we show a series of representative snapshots from our steered MD trajectories (Fig. 4A), as well as the average force exerted on bsf in order to separate the beta sheet layers as a function of separation distance (Fig. 4B). In Fig. 4B we also show the corresponding average values for the electrostatic and van der Waals interaction energies between the layers as a function of separation distance. Supplementary Data (Fig. S8) show individual figures of force versus separation and energetics versus separation. Figure 4C shows plots of the average number of hydrogen bonds between the beta sheet layers as a function of separation distance. Fig. S9 shows hydrogen-bonding data for each of the 10 steered MD simulations. The force plots each demonstrate an early peak at the beginning of the separation between layers, which occurs between ∼ 35-40 angstroms of separation distance (Fig. 4B and S8). In 8 out of 10 simulations, a distinct secondary force peak occurs between approximately 50-55 angstroms, while in 2 out of 10 simulations this peak is more muted. Finally, in all 10 simulations, a third distinct force peak occurs at approximately 60-65 angstroms.

**Figure 4.**
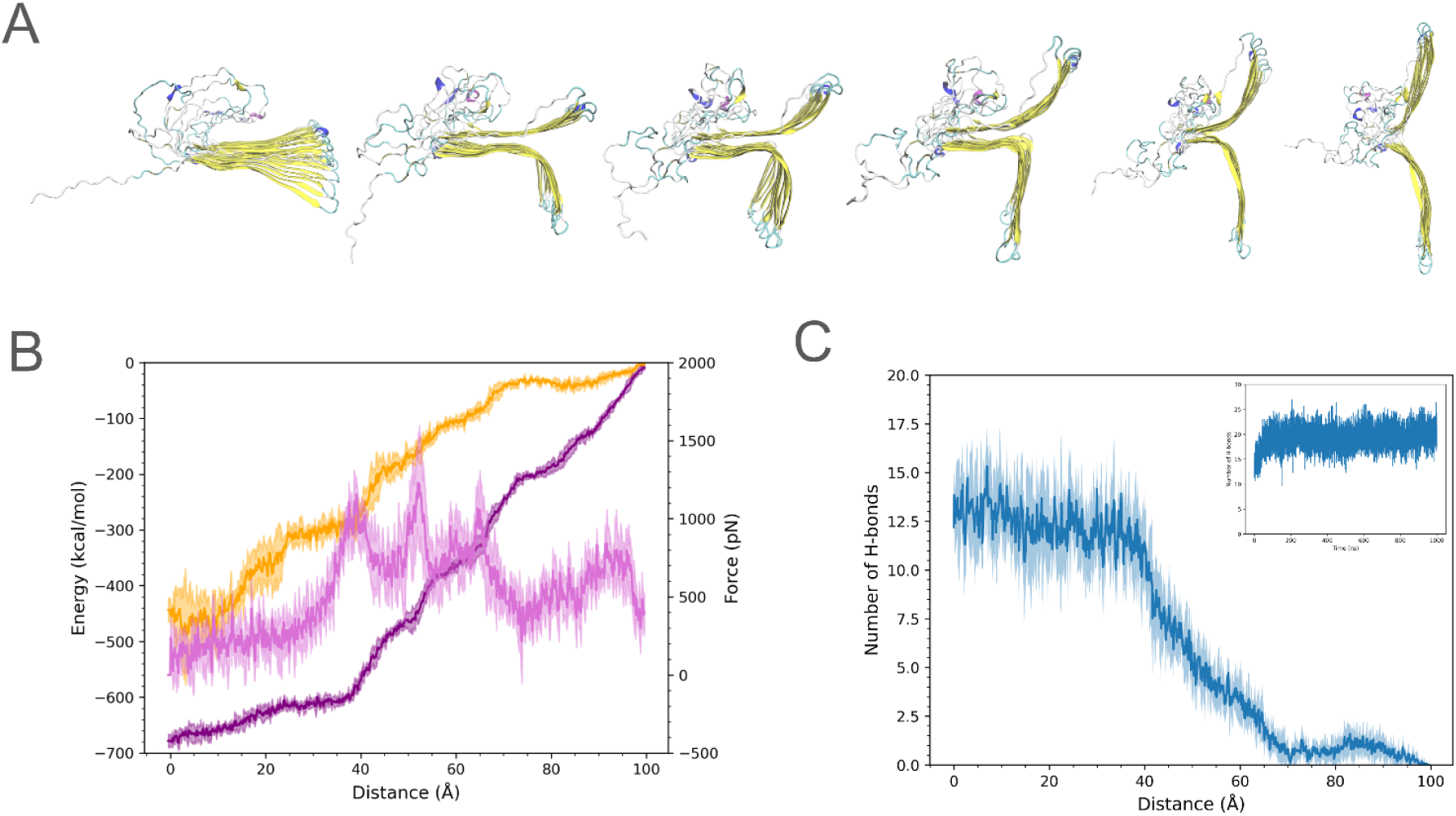
Steered molecular dynamics (SMD) of the bsf protein. (A) Sequence of snapshots of bsf over a 100 angstrom pulling distance (snapshots correspond to pulling distances of 0, 30, 47, 57, 75, and 99 angstroms), generated by SMD forces being applied at the hairpin turns as described in Methods (snapshots shown are from run 1), (B) Averaged force and averaged interaction energy profiles across all ten steered MD simulations plotted as a function of the pulling distance. The applied force for pulling apart the bsf protein is shown in light pink (shaded region indicates the standard deviation across 10 simulations). The force curve is overlaid with the van der Waals (dark magenta) and electrostatic (orange) interaction energies, which are calculated between the atoms of the upper and lower beta sheets using the cpptraj lie function. (C) Intramolecular hydrogen bond count as a function of the pulling distance. The VMD hbonds plugin was used to calculate the hydrogen bonds, and then they were averaged across all ten of the trajectories. The inset shows the baseline average hydrogen-bond fluctuations across our three unperturbed equilibrium trajectories, dmonstrating that hydrogen bonds are stable without SMD forces.

In each simulation, once the separation between the layers exceeds approximately 60 angstroms, the force curves show greater variability and tend to increase linearly as the system is pulled apart to a large extent and becomes considerably overextended. Correspondingly, we also present the calculations of the electrostatic and van der Waals interactions between the two layers of the bsf protein by performing a linear interaction energy calculation between the residues in the top and bottom layers (Figure S8). The electrostatic and Lennard-Jones components of the interaction energy between the beta-sheet layers also change in a stepwise manner, eventually going to zero as the layers are pulled completely apart from one another, with the Lennard-Jones interaction energy always being somewhat more negative (i.e., stronger) than the electrostatic interactions through the steered MD simulations. Hydrogen-bonding data show that the average number of H-bonding interactions between the two layers of bsf begins to decrease significantly around 40 angstroms and drops to approximately zero by around 70 angstroms (Figure 4C). This is the same range over which the three major force peaks described above are observed, suggesting that the hydrogen bonds between the layers contribute to the stability of the interactions between the beta sheet layers. Figure S9 shows the specific hydrogen-bonding data for each steered MD simulation, indicating that this trend holds across all simulations. For comparison, Figure S10 shows the hydrogen-bonding data for the three one-microsecond equilibrium simulations, demonstrating that when the bsf protein is not pulled apart using steered MD, the number of hydrogen bonds remains largely stable. Other beta-sheet rich systems such as spider silk protein have also been tested for their structural resilience under force using the steered MD method (Xiao et al. 2013; Yuan et al. 2025), but to our knowledge this is the first application of this method to understand the mechanical toughness of the bsf protein in barnacle shells.

In our steered MD simulations, when placing the bsf protein under mechanical stress, we discovered that bsf requires large forces to deform its structure as the beta sheet layers are pulled apart. As discussed, the peaks in the force-extension curves are well-correlated with specific hydrogen-bonding interactions between the layers being overcome. Therefore, following the simulations in which bsf is pulled apart, we ran a series of simulations starting from the final configuration of the first steered MD run to test whether the bsf protein could spontaneously reform its original structure. In these simulations, we observed that the number of hydrogen bonds increases as the beta-sheet layers come back together, and that the beta-sheet layers return to a much lower RMSD relative to the initial structure than at the end of the steered MD simulations. These results show that the structure can return toward a conformation similar to its original native fold, a process we refer to as “self-healing.” We attribute bsf’s ability to do this to a buildup of mechanical strain energy in the system upon distortion under force, with hydrogen-bond reformation also contributing to the “self-healing” process. Essentially, once the external forces are released, the mechanical strain energy can be reduced, driving the system back toward a lower-energy geometry as hydrogen bonds are sequentially reestablished in a stepwise fashion.

Specifically, Figure 5 shows representative snapshots from the second reforming simulation, demonstrating that the bsf protein begins to return to a configuration similar to its starting configuration. During this process, the electrostatic and van der Waals interaction energies both become more negative, and the number of hydrogen bonds increases, opposite to what was observed when pulling the bsf beta sheets apart (Fig. 5 B, C and S11, S12). In particular, in runs 2 and 4 we observe a large number of hydrogen bonds formed over 1 microsecond; run 3 reforms an equivalent number of hydrogen bonds over 2 microseconds, and in run 1 we stopped the simulation at 500 ns after partial hydrogen bond reformation. Figures 5D, S13, and S14 show reformation of the original bsf structure by examining the protein RMSD relative to its initial folded structure. Across all simulations, once approximately 20-35 H-bonds have reformed, the structure returns to slightly above 5 angstroms RMSD in runs 1 and 3, while it returns to within 5 angstroms RMSD in runs 2 and 4, relative to the initial structure. In Figure S14, we show that RMSD values are higher when we also account for the disordered linkers, as expected given their greater conformational flexibility. This high degree of structural recovery of the bsf protein after such an extreme deformation, as applied during the steered MD simulations, has implications for barnacle shell resilience under hydrodynamic forces or physical force from predators. One would expect the deformation level in bsf proteins in the barnacle shell to be much less extreme than that exerted during our steered MD simulations, which pull at very fast speeds under non-equilibrium conditions. Therefore, this suggests that bsf protein recovery via the H-bond network that exists between its beta-sheet layers is a feature that makes the shell matrix extremely robust. Another example of “self-healing” behavior in systems rich in beta secondary structure is found in silk-inspired beta-solenoid proteins, which are stabilized by hydrogen-bonding interactions as they stack (Zhao et al. 2017).

**Figure 5.**
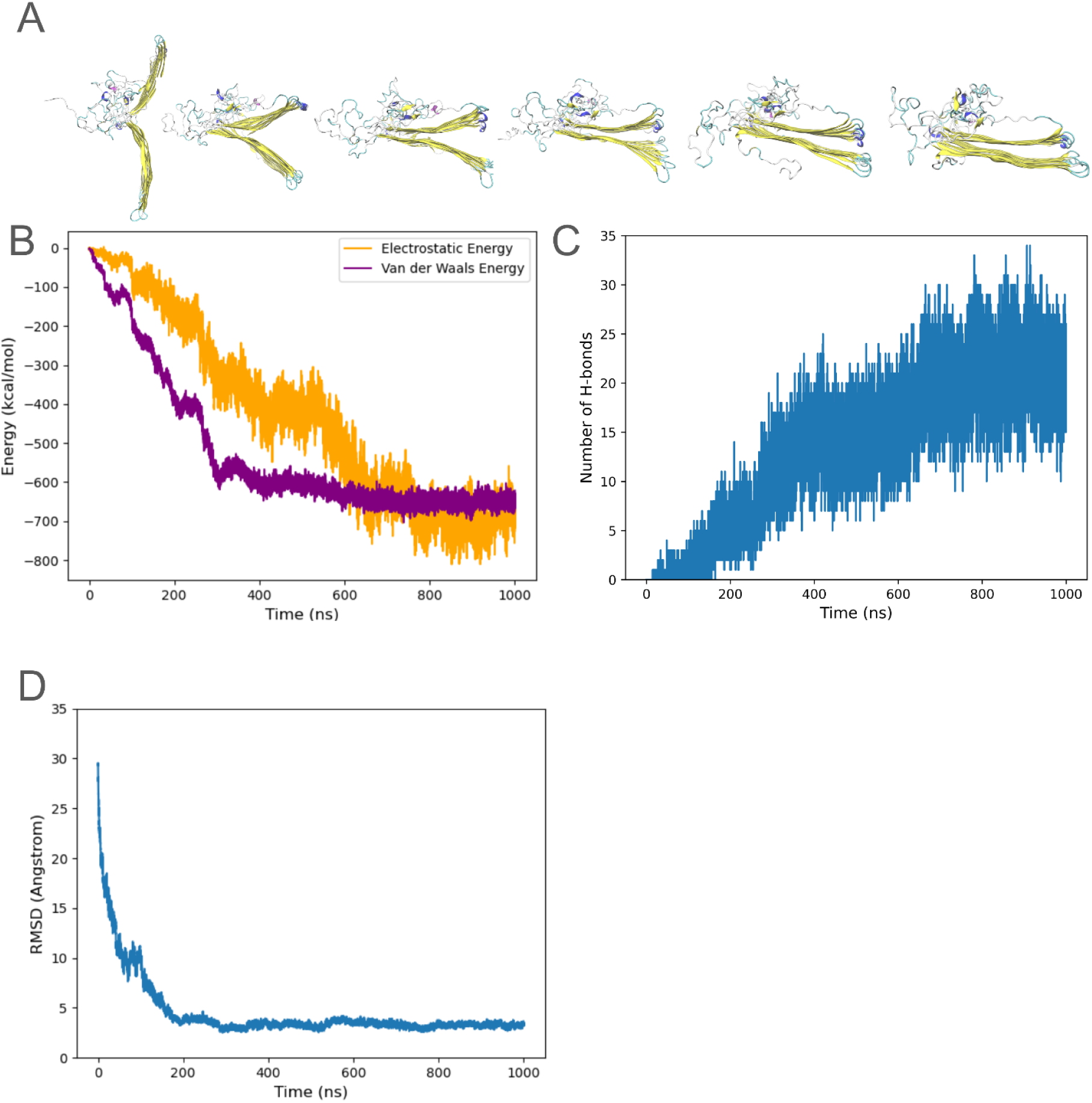
Structural relaxation of bsf following steered MD. (A) Sequence of snapshots (corresponding to time points of 0, 100, 160, 300, 700, and 1000 ns) from the equilibrium production trajectory (reform run 2) depicting bsf structural relaxation after it was mechanically extended under steered MD force. (B) Energy profiles during the relaxation process, highlighting electrostatic (orange) and van der Waals (dark magenta) components (calculated using the cpptraj lie function, between the residues of the upper and lower beta sheets, and using the default lie cutoff distance for interaction). (C) Recovery of the intramolecular hydrogen bonds between residues of the upper and lower beta sheets over a microsecond during the structural relaxation process. Hydrogen bonds were calculated using VMD hbonds plugin using the default hydrogen bond distance cutoff and angle. (D) RMSD over time, calculated relative to the unperturbed pre-pulling bsf structure. RMSD is calculated based on the alpha carbons of the amino acids in the beta strands of the upper and lower layers of the bsf protein. Pytraj was used to calculate the RMSD profiles. All data in this figure were calculated from the reform run 2.

## 4. Conclusion

For the barnacle *Amphibalanus amphitrite*, the identification of the bsf protein as a major structural component of its shell (Han et al. 2024), and the characterization of its three-dimensional structure were important steps forward for developing a better understanding of shell formation in these organisms. In our work, molecular simulations probing the dynamic motion and force response of bsf, as well as its capacity for calcium and chitin binding, have provided further insight into the molecular-scale mechanisms of barnacle shell proteins. In particular, we have identified that bsf is a very stable protein structure, may have distinct regions that are involved in calcite and chitin binding within the barnacle shell environment, and has the capacity to resist large deformations under force due to the elaborate network of hydrogen bonds that exist between its two beta sheet layers. Therefore, beyond its importance for the barnacle shell, this protein’s features make it an interesting candidate for applications in areas such as bio-inspired design of self-healing biomaterials. While we have probed bsf dynamics under standard conditions, additional MD studies are warranted, for example, to examine how bsf responds to changes in temperature, salinity, and pH that a barnacle may experience in its natural environment. In addition, simulations that include carbonate ions and the structure of the calcite lattice could provide further insight about the role of bsf in the shell environment. Beyond bsf interactions with calcite and chitin, the protein is expected to interact with other bsf proteins to form multimeric states, as well as with other barnacle shell protein components. While creating a model of the protein milieu within the barnacle shell is a daunting task, ultimately, in order to better understand shell dynamics, a more complete model of bsf, other structural shell proteins, as well as barnacle glue proteins, calcite, chitin, etc., is needed as work in this area progresses. Altogether, our computational approach provides molecular-scale dynamical insights into the bsf protein that are not accessible to experimental methods alone, and is a critical next step in understanding barnacle shell formation and dynamics.

## Author contributions: CRediT

**Daniela Agne:** Writing -reviewing and editing, Writing -original draft, Visualization, Validation, Methodology, Investigation, Formal Analysis, Data curation, Conceptualization. **Sara Kuwar:** Writing -reviewing and editing, Writing -original draft, Visualization, Validation, Methodology, Investigation, Formal Analysis, Data curation, Conceptualization. **Gary H. Dickinson:** Writing -reviewing and editing, Writing -original draft, Supervision, Project administration, Methodology, Investigation, Conceptualization. **Joseph L. Baker:** Writing -reviewing and editing, Writing -original draft, Visualization, Supervision, Resources, Project administration, Methodology, Investigation, Funding acquisition, Formal Analysis, Data curation, Conceptualization

## Declaration of generative AI and AI-assisted technologies in the manuscript preparation process

During the preparation of this work, the authors used Gemini and Grammarly to refine the manuscript’s language for readability and grammatical correctness. After using these tools, the authors reviewed and edited the content as needed and took full responsibility for the published article.

## Data availability

Initial parameter and coordinate files, along with an accompanying README description, supporting the modeling and simulations reported in this study are publicly available in Zenodo at https://doi.org/10.5281/zenodo.25167334 under a Creative Commons Attribution 4.0 International (CC BY 4.0) license. Additional simulation trajectory data are available from the corresponding author upon reasonable request.

## Acknowledgements

The authors acknowledge use of the ELSA high-performance computing cluster at The College of New Jersey, funded by the NSF under grant numbers OAC-1826915 and OAC-2320244. We thank the TCNJ HPC Administrator, Shawn Sivy, for technical assistance. We thank the TCNJ Chemistry and Biology Departments for their continued support. SK and DA gratefully acknowledge support through the TCNJ Chemistry Department Brian McGuinness Endowment Fund in Support of Undergraduate Research in Chemistry. JLB, DA, and SK also acknowledge support from the Barbara Meyers Pelson Faculty-Student Engagement Endowment Fund. JLB is also a member of the MERCURY Consortium, which is supported by NSF grant CHE-2018472.

## References

Abramson, Josh, Jonas Adler, Jack Dunger, et al. 2024. “Accurate Structure Prediction of Biomolecular Interactions with AlphaFold 3.” Nature 630 (8016): 493–500.

Ali, Abid, David Culliton, Shah Fahad, Zafar Ali, En-Tang Kang, and Liqun Xu. 2024. “Nature-Inspired Anti-Fouling Strategies for Combating Marine Biofouling.” Progress in Organic Coatings 189 (108349): 108349.

Anderson, D. T. 1993. Barnacles. 1993rd ed. Springer.

Åqvist, Johan, Petra Wennerström, Martin Nervall, Sinisa Bjelic, and Bjørn O. Brandsdal. 2004. “Molecular Dynamics Simulations of Water and Biomolecules with a Monte Carlo Constant Pressure Algorithm.” Chemical Physics Letters 384 (4–6): 288–294.

Assadizadeh, Mohammad, Nima Goodarz, Amir Hossein Mahdavi Pak, Seyyed Mohammad Hasan Haghayeghi, and Maryam Azimzadeh Irani. 2023. “Structural Investigation of Amphibalanus Amphitrite Cement Proteins: An in Silico Study.” Bioinspired Biomimetic and Nanobiomaterials 12 (4): 140–152.

Barnes, H., Waltraud Klepal, and B. D. Mitchell. 1976. “The Organic and Inorganic Composition of Some Cirripede Shells.” Journal of Experimental Marine Biology and Ecology 21 (2): 119–127.

Callow, James A., and Maureen E. Callow. 2011. “Trends in the Development of Environmentally Friendly Fouling-Resistant Marine Coatings.” Nature Communications 2 (1): 244.

Callow, Maureen E., and James E. Callow. 2002. “Marine Biofouling: A Sticky Problem.” *Biologist (London*, England) 49 (1): 10–14.

Case, David A., Hasan Metin Aktulga, Kellon Belfon, et al. 2023. “AmberTools.” Journal of Chemical Information and Modeling 63 (20): 6183–6191.

Case, David A., David S. Cerutti, Vinícius Wilian D. Cruzeiro, et al. 2025. “Recent Developments in Amber Biomolecular Simulations.” Journal of Chemical Information and Modeling 65 (15): 7835– 7843.

Chang, Ying Shi, Catherine J. Munro, Luca Fortunato, et al. 2024. “Macrofouling Remediation Strategies for Water Intakes of Desalination and Other Industrial Plants – A Review.” Desalination 590 (117987): 117987.

Chávez, M. Isabel, Cecilia Andreu, Paloma Vidal, et al. 2005. “On the Importance of Carbohydrate-Aromatic Interactions for the Molecular Recognition of Oligosaccharides by Proteins: NMR Studies of the Structure and Binding Affinity of AcAMP2-like Peptides with Non-Natural Naphthyl and Fluoroaromatic Residues.” Chemistry—A European Journal 11 (23): 7060–7074.

Chen, Hsi-Nien, Ling Ming Tsang, Ving Ching Chong, and Benny K. K. Chan. 2014. “Worldwide Genetic Differentiation in the Common Fouling Barnacle, Amphibalanus Amphitrite.” Biofouling 30 (9): 1067– 1078.

Degiuli, Nastia, Ivana Martić, Carlo Giorgio Grlj, and Mingyang Zhang. 2025. “The Detrimental Impact of Biofilm on Ship Fuel Consumption and CO2 Emissions.” Energy Conversion and Management: X 28 (101296): 101296.

Dickinson, Gary H., Irving E. Vega, Kathryn J. Wahl, et al. 2009. “Barnacle Cement: A Polymerization Model Based on Evolutionary Concepts.” The Journal of Experimental Biology 212 (Pt 21): 3499– 3510.

Endo, Hirotoshi, Yasuaki Takagi, Noriaki Ozaki, Toshihiro Kogure, and Toshiki Watanabe. 2004. “A Crustacean Ca2+-Binding Protein with a Glutamate-Rich Sequence Promotes CaCO3 Crystallization.” The Biochemical Journal 384 (Pt 1): 159–167.

Gao, Mu, Matthias Wilmanns, and Klaus Schulten. 2002. “Steered Molecular Dynamics Studies of Titin I1 Domain Unfolding.” Biophysical Journal 83 (6): 3435–3445.

Giesa, Tristan, Carole C. Perry, and Markus J. Buehler. 2016. “Secondary Structure Transition and Critical Stress for a Model of Spider Silk Assembly.” Biomacromolecules 17 (2): 427–436.

Gotliv, Bat-Ami, Naama Kessler, Jan L. Sumerel, et al. 2005. “Asprich: A Novel Aspartic Acid-Rich Protein Family from the Prismatic Shell Matrix of the Bivalve Atrina Rigida.” Chembiochem: A European Journal of Chemical Biology 6 (2): 304–314.

Grant, Oliver C., Daniel Wentworth, Samuel G. Holmes, et al. 2026. “Generating 3D Models of Complex Carbohydrates with GLYCAM-Web.” Nature Methods 23 (4): 720–723.

Han, Zhaofang, Zhixuan Wang, Daniel Rittschof, et al. 2024. “New Genes Helped Acorn Barnacles Adapt to a Sessile Lifestyle.” Nature Genetics 56 (5): 970–981.

Hawkins, S. J. 1981. “The Influence of Season and Barnacles on the Algal Colonization of Patella Vulgata Exclusion Areas.” Journal of the Marine Biological Association of the United Kingdom. Marine Biological Association of the United Kingdom 61 (1): 1–15.

Holm, Eric R. 2012. “Barnacles and Biofouling.” Integrative and Comparative Biology 52 (3): 348–355.

Hopkins, Chad W., Scott Le Grand, Ross C. Walker, and Adrian E. Roitberg. 2015. “Long-Time-Step Molecular Dynamics through Hydrogen Mass Repartitioning.” Journal of Chemical Theory and Computation 11 (4): 1864–1874.

Hudak, Dave, Doug Johnson, Alan Chalker, et al. 2018. “Open OnDemand: A Web-Based Client Portal for HPC Centers.” Journal of Open Source Software 3 (25): 622.

Humphrey, W., A. Dalke, and K. Schulten. 1996. “VMD: Visual Molecular Dynamics.” Journal of Molecular Graphics 14 (1): 33–8, 27–8.

Isralewitz, B., J. Baudry, J. Gullingsrud, D. Kosztin, and K. Schulten. 2001. “Steered Molecular Dynamics Investigations of Protein Function.” Journal of Molecular Graphics & Modelling 19 (1): 13–25.

Isralewitz, B., M. Gao, and K. Schulten. 2001. “Steered Molecular Dynamics and Mechanical Functions of Proteins.” Current Opinion in Structural Biology 11 (2): 224–230.

Izadi, Saeed, Ramu Anandakrishnan, and Alexey V. Onufriev. 2014. “Building Water Models: A Different Approach.” The Journal of Physical Chemistry Letters 5 (21): 3863–3871.

Izrailev, Sergei, Sergey Stepaniants, Barry Isralewitz, et al. 1999. “Steered Molecular Dynamics.” *Computational Molecular Dynamics: Challenges, Methods*, Ideas, 39–65.

Jana, Suvamay, Anne Grethe Hamre, Patricia Wildberger, et al. 2016. “Aromatic-Mediated Carbohydrate Recognition in Processive Serratia Marcescens Chitinases.” The Journal of Physical Chemistry. B 120 (7): 1236–1249.

Jorgensen, William L., Jayaraman Chandrasekhar, Jeffry D. Madura, Roger W. Impey, and Michael L. Klein. 1983. “Comparison of Simple Potential Functions for Simulating Liquid Water.” The Journal of Chemical Physics 79 (2): 926–935.

Joung, In Suk, and Thomas E. Cheatham 3rd. 2008. “Determination of Alkali and Halide Monovalent Ion Parameters for Use in Explicitly Solvated Biomolecular Simulations.” The Journal of Physical Chemistry. B 112 (30): 9020–9041.

Khalifa, Gal Mor, Steve Weiner, and Lia Addadi. 2011. “Mineral and Matrix Components of the Operculum and Shell of the Barnacle *Balanus Amphitrite*: Calcite Crystal Growth in a Hydrogel.” Crystal Growth & Design 11 (11): 5122–5130.

Kim, Youngrong, and Refik Ozyurt. 2025. “Underestimated Penalty of Hull Fouling: A Scenario-Based Analysis of GHG Emissions from Global Shipping.” Applied Ocean Research 165 (104870): 104870.

Kirschner, Karl N., Austin B. Yongye, Sarah M. Tschampel, et al. 2008. “GLYCAM06: A Generalizable Biomolecular Force Field. Carbohydrates.” Journal of Computational Chemistry 29 (4): 622–655.

Kumar, Akshita, Harini Mohanram, Jianguo Li, Hortense Le Ferrand, Chandra S. Verma, and Ali Miserez. 2020. “Disorder–order Interplay of a Barnacle Cement Protein Triggered by Interactions with Calcium and Carbonate Ions: A Molecular Dynamics Study.” Chemistry of Materials 32 (20): 8845–8859.

Lemke, Tobias, Moritz Edte, Denis Gebauer, and Christine Peter. 2021. “Three Reasons Why Aspartic Acid and Glutamic Acid Sequences Have a Surprisingly Different Influence on Mineralization.” The Journal of Physical Chemistry. B 125 (36): 10335–10343.

Lewis, Alexis C., Daniel K. Burden, Kathryn J. Wahl, and Richard K. Everett. 2014. “Electron Backscatter Diffraction (EBSD) Study of the Structure and Crystallography of the Barnacle Balanus Amphitrite.” JOM (Warrendale, Pa.: 1989) 66 (1): 143–148.

Li, Chao, Gang Wang, Kaiyun Chen, et al. 2020. “Analysis of Removing Barnacles Attached on Rough Substrate with Cleaning Robot.” Journal of Marine Science and Engineering 8 (8): 569.

Loncharich, R. J., B. R. Brooks, and R. W. Pastor. 1992. “Langevin Dynamics of Peptides: The Frictional Dependence of Isomerization Rates of N-Acetylalanyl-N’-Methylamide.” Biopolymers 32 (5): 523– 535.

Madland, Eva, Zarah Forsberg, Yong Wang, et al. 2021. “Structural and Functional Variation of Chitin-Binding Domains of a Lytic Polysaccharide Monooxygenase from Cellvibrio Japonicus.” The Journal of Biological Chemistry 297 (4): 101084.

Maier, James A., Carmenza Martinez, Koushik Kasavajhala, Lauren Wickstrom, Kevin E. Hauser, and Carlos Simmerling. 2015. “ff14SB: Improving the Accuracy of Protein Side Chain and Backbone Parameters from ff99SB.” Journal of Chemical Theory and Computation 11 (8): 3696–3713.

Mao, Maochao, Leon Ahrens, Julian Luka, et al. 2024. “Material-Specific Binding Peptides Empower Sustainable Innovations in Plant Health, Biocatalysis, Medicine and Microplastic Quantification.” Chemical Society Reviews 53 (12): 6445–6510.

Martínez, L., R. Andrade, E. G. Birgin, and J. M. Martínez. 2009. “PACKMOL: A Package for Building Initial Configurations for Molecular Dynamics Simulations.” Journal of Computational Chemistry 30 (13): 2157–2164.

Min, Tiantian, Zhongna Zhang, Lan Chen, and Jingan Li. 2025. “Recent Advances in Barnacle-Inspired Biomaterials in the Field of Biomedical Research.” Materials 18 (3): 502.

Nardone, Jessica A., Shrey Patel, Kyle R. Siegel, et al. 2018. “Assessing the Impacts of Ocean Acidification on Adhesion and Shell Formation in the Barnacle Amphibalanus Amphitrite.” Frontiers in Marine Science 5 (October). 10.3389/fmars.2018.00369.

Nova, Andrea, Sinan Keten, Nicola M. Pugno, Alberto Redaelli, and Markus J. Buehler. 2010. “Molecular and Nanostructural Mechanisms of Deformation, Strength and Toughness of Spider Silk Fibrils.” Nano Letters 10 (7): 2626–2634.

Nurhalimi, Nur Izzati, Sri Aisyah Adim, Noorashikin Md Noor, and Azlan Abas. 2025. “Marine Biofouling and Antifouling: A Decade of Systematic Review on the Environmental Risks to Coastal Water Systems.” Biofouling 41 (10): 965–980.

Politi, Yael, Julia Mahamid, Harvey Goldberg, Steve Weiner, and Lia Addadi. 2007. “Asprich Mollusk Shell Protein: In Vitro Experiments Aimed at Elucidating Function in CaCO3 Crystallization.” CrystEngComm 9 (12): 1171.

Salomon-Ferrer, Romelia, Andreas W. Götz, Duncan Poole, Scott Le Grand, and Ross C. Walker. 2013. “Routine Microsecond Molecular Dynamics Simulations with AMBER on GPUs. 2. Explicit Solvent Particle Mesh Ewald.” Journal of Chemical Theory and Computation 9 (9): 3878–3888.

Shaw, Jazmine, Yeram Kang, Callie Triano, et al. 2024. “Comparative Assessment of Shell Structural, Mechanical, and Elemental Properties in Adult Acorn Barnacles.” Diversity 16 (8): 482.

Tian, Chuan, Koushik Kasavajhala, Kellon A. A. Belfon, et al. 2020. “Ff19SB: Amino-Acid-Specific Protein Backbone Parameters Trained against Quantum Mechanics Energy Surfaces in Solution.” Journal of Chemical Theory and Computation 16 (1): 528–552.

Xiao, Senbo, Shijun Xiao, and Frauke Gräter. 2013. “Dissecting the Structural Determinants for the Difference in Mechanical Stability of Silk and Amyloid Beta-Sheet Stacks.” Physical Chemistry Chemical Physics 15 (22): 8765–8771.

Yin, Jun, Ya-Pu Zhao, and Ru-Zeng Zhu. 2005. “Molecular Dynamics Simulation of Barnacle Cement.” *Materials Science & Engineering. A, Structural Materials: Properties*, Microstructure and Processing 409 (1-2): 160–166.

Yuan, Zhaoting, Bohuan Fang, Qixin He, Hao Wei, Haiming Jian, and Lujia Zhang. 2025. “Molecular Dynamics Study of the Structure and Mechanical Properties of Spider Silk Proteins.” Biomacromolecules 26 (1): 601–608.

Zhao, Binwu, Martien A. Cohen Stuart, and Carol K. Hall. 2017. “Navigating in Foldonia: Using Accelerated Molecular Dynamics to Explore Stability, Unfolding and Self-Healing of the β-Solenoid Structure Formed by a Silk-like Polypeptide.” PLoS Computational Biology 13 (3): e1005446.

