## Supporting Information for "Barnacle shell formation protein bsf exhibits self-healing and calcium and chitin binding capacity, as revealed by computational modeling and molecular dynamics simulations"

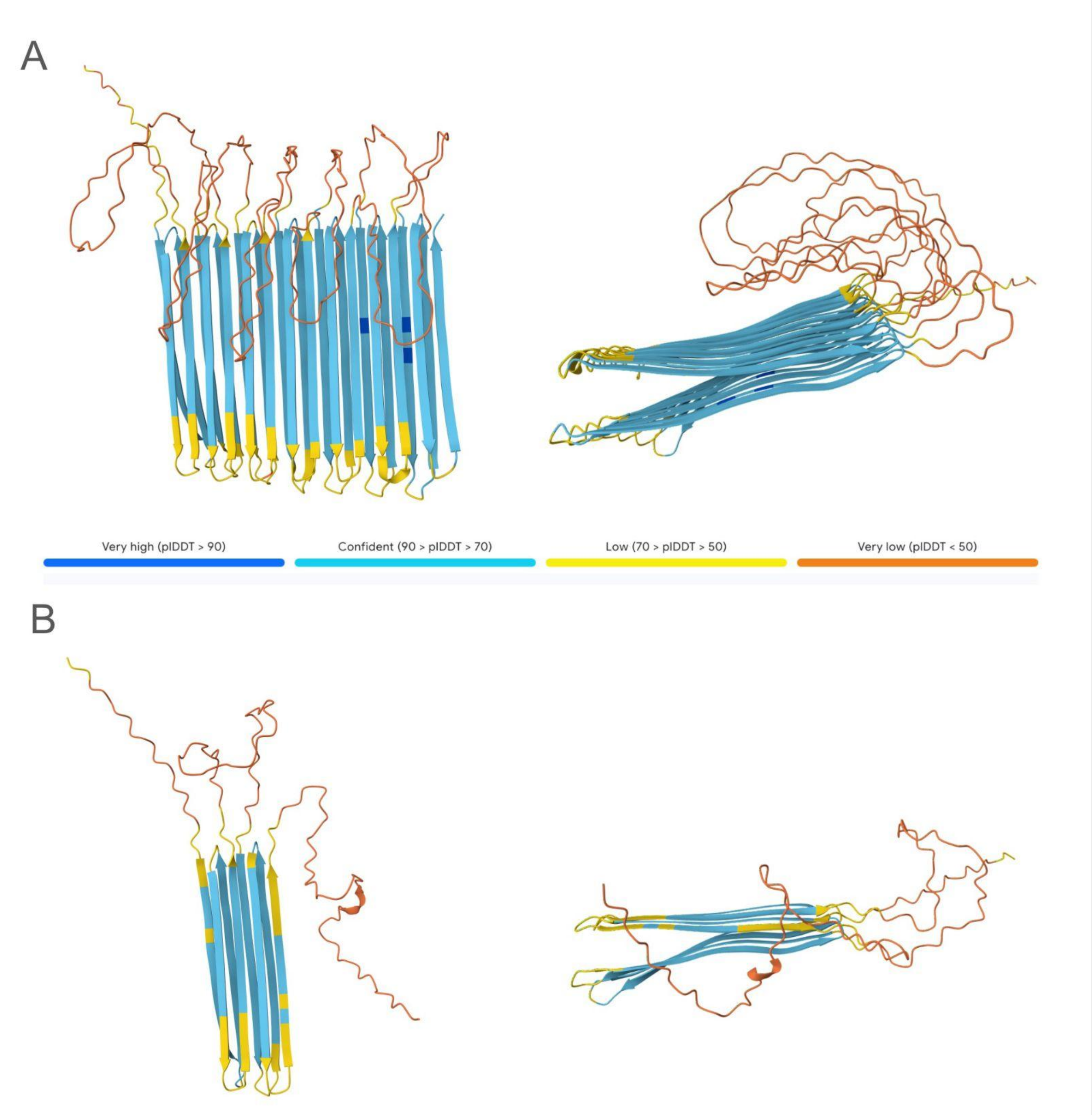


**Figure S1. AlphaFold3 images of the complete bsf protein and bsf motifs 1-2.** (A) Two different views of the (A) complete bsf protein and (B) motifs 1-2 of the bsf protein, colored by the AlphaFold3 pLDDT score.

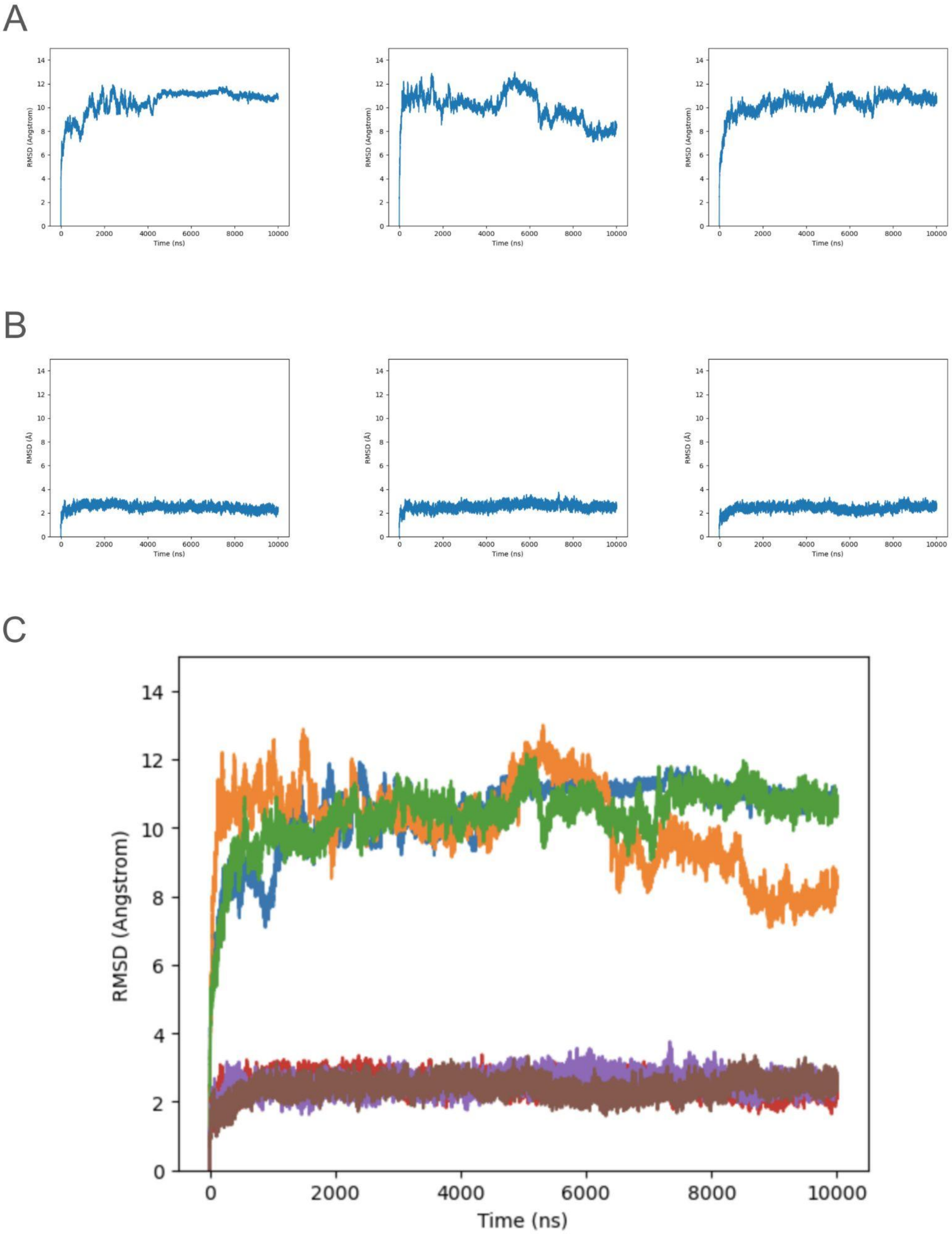



**Figure S2.** The root mean square deviation (RMSD) of the (A) complete bsf protein structure and (B) the bsf protein structure not including the unstructured linker regions was calculated based on the alpha carbon coordinates. Panels (A) and (B) represent simulation runs 1-3, respectively. Panel (C) shows all of the curves from (A) and (B) together on one figure.

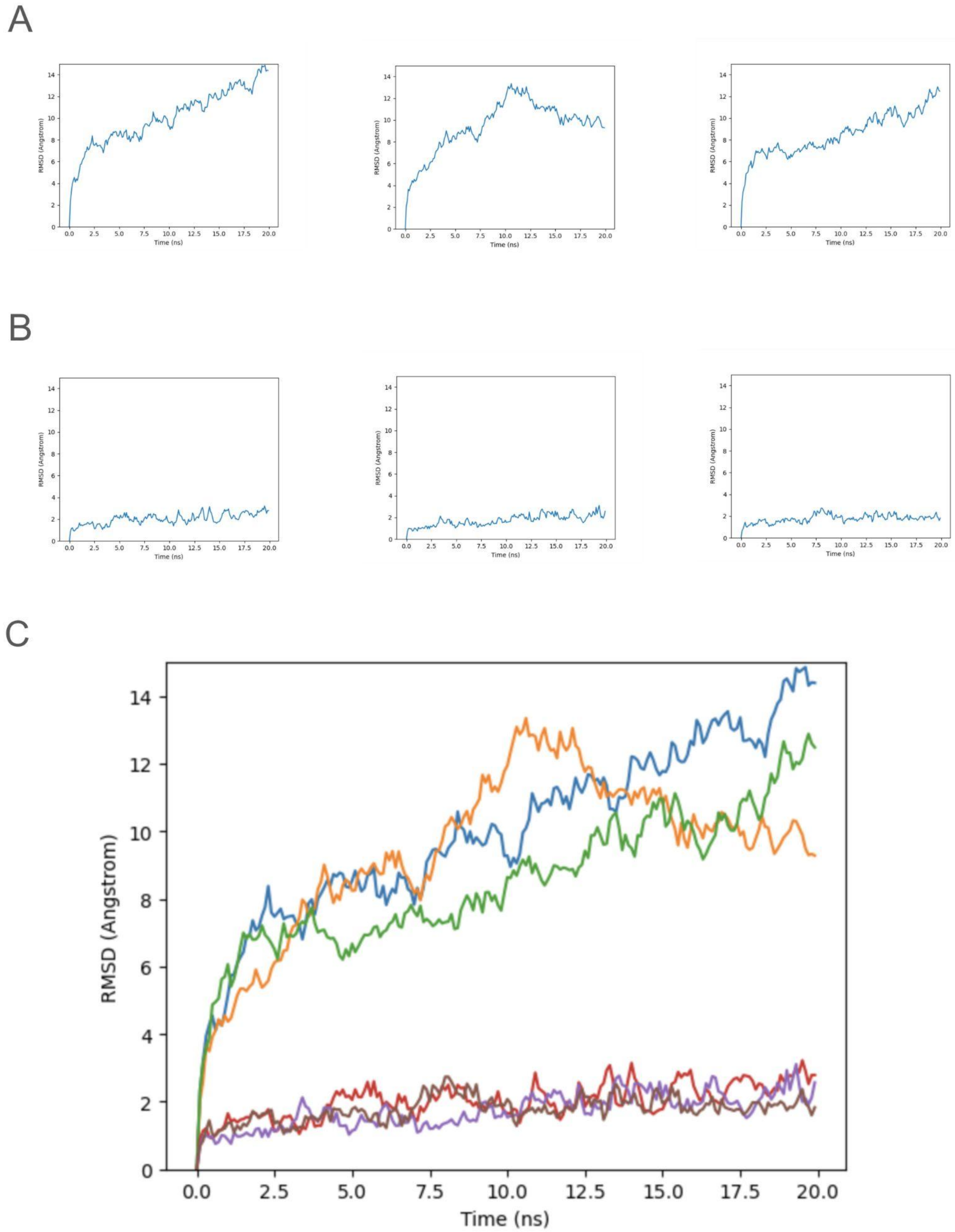


**Figure S3.** The root mean square deviation (RMSD) of (A) bsf protein motifs 1-2 and (B) the bsf protein motifs 1-2 not including the unstructured linker regions was calculated based on the alpha carbon coordinates. Panels (A) and (B) represent simulation runs 1-3, respectively. Panel (C) shows all of the curves from (A) and (B) together on one figure.

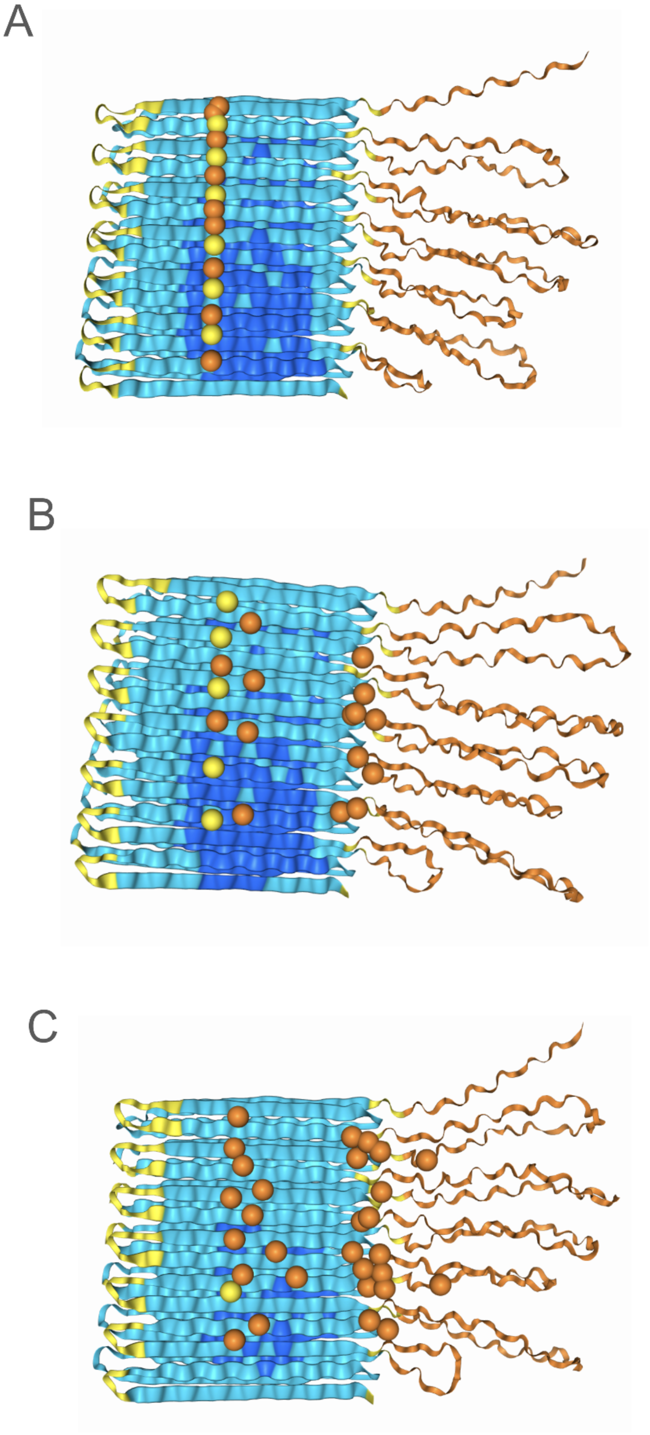



**Figure S4. AlphaFold3 Prediction of Calcium Placements.** Predictions of calcium binding sites from AlphaFold3 are shown, with the coloring corresponding to the plDDT score (dark blue: plDDT > 90; cyan: 90 > plDDT > 70; yellow: 70 > plDDT > 50; orange: plDDT < 50). Models with 15, 20, and 30 calcium ions are shown.

| #of $Ca^{2+}$ in AF3 Models | Structure/File Type | Asp-$Ca^{2+}$ | XAsp-$Ca^{2+}$ | Total Bound |
| --- | --- | --- | --- | --- |
| 10 | PDB Structure | 4 | 4 | 8 |
| 5 | PDB Structure | 0 | 4 | 4 |
| 1 | PDB Structure | 0 | 0 | 0 |

**Table S1.** Data from bsf AlphaFold3 models in which 1, 5, and 10 calcium ions were selected for binding predictions to the bsf protein. We defined calcium/protein interaction as those cases in which the calcium ion and protein atoms were within a 3 angstrom cutoff. The Asp-Ca2+ column indicates those ions that were nearby a single aspartic acid, and the XAsp-Ca2+ column indicates those ions that were nearby more than one aspartic acid.

| # of $Ca^{2+}$ | Run # | Asp-$Ca^{2+}$ | Glu-$Ca^{2+}$ | XAsp-$Ca^{2+}$ | XGlu-$Ca^{2+}$ | Asp-Glu-$Ca^{2+}$ | Total Bound |
| --- | --- | --- | --- | --- | --- | --- | --- |
| 10 | Run 1 | 2 | 1 | 6 | 0 | 1 | 10 [8] |
| 10 | Run 2 | 3 | 1 | 6 | 0 | 0 | 10 [7] |

**Table S2.** Data from two MD simulations of the bsf protein which were initiated from the AlphaFold3 model that included 10 calcium ions in its binding prediction. We defined calcium/protein interaction as those cases in which the calcium ion and protein atoms were within a 3 angstrom cutoff. The Asp-$Ca^{2+}$ and Glu-$Ca^{2+}$ columns indicate those ions that were nearby a single aspartic or glutamic acid, respectively. The XAsp-$Ca^{2+}$ and XGlu-$Ca^{2+}$ columns indicate those ions that were nearby more than one aspartic or glutamic acid simultaneously, respectively. The Asp-Glu-$Ca^{2+}$ column indicates cases in which an ion was simultaneously interacting with one each of an aspartic and glutamic acid. Finally, the Total Bound column shows the total number of bound calcium ions, and the total number of calcium ions bound along the main electrostatic aspartic acid-rich stripe on the top beta sheet layer of bsf (in brackets). We analyzed the final frame of the MD simulations to count the number of bound ions.

| # of $Ca^{2+}$ | Run # | Asp-$Ca^{2+}$ | Glu-$Ca^{2+}$ | XAsp-$Ca^{2+}$ | XGlu-$Ca^{2+}$ | Asp-Glu-$Ca^{2+}$ | Total Bound |
|---|---|---|---|---|---|---|---|
| 15 | Run 1 | 1 | 3 | 3 | 0 | 3 | 10 [4] |
| 15 | Run 2 | 1 | 3 | 4 | 1 | 1 | 10 [5] |
| 15 | Run 3 | 2 | 3 | 4 | 0 | 2 | 11 [6] |
| 20 | Run 1 | 5 | 2 | 3 | 0 | 1 | 11 [6] |
| 20 | Run 2 | 1 | 2 | 3 | 1 | 2 | 9 [4] |
| 20 | Run 3 | 3 | 6 | 3 | 0 | 1 | 13 [5] |
| 50 | Run 1 | 3 | 5 | 5 | 0 | 3 | 16 [7] |
| 50 | Run 2 | 3 | 4 | 5 | 1 | 3 | 16 [7] |
| 50 | Run 3 | 3 | 5 | 4 | 1 | 2 | 15 [6] |

**Table S3.** Data from nine MD simulations of the bsf protein which were initiated from our calcium bath simulations in which 15, 20, or 50 calcium ions were initially distributed throughout the solvent box and then dynamically simulated to assess their interactions with the bsf protein. We defined calcium/protein interaction as those cases in which the calcium ion and protein atoms were within a 3 angstrom cutoff. The Asp-$Ca^{2+}$ and Glu-$Ca^{2+}$ columns indicate those ions that were nearby a single aspartic or glutamic acid, respectively. The XAsp-$Ca^{2+}$ and XGlu-$Ca^{2+}$ columns indicate those ions that were nearby more than one aspartic or glutamic acid simultaneously, respectively. The Asp-Glu-$Ca^{2+}$ column indicates cases in which an ion was simultaneously interacting with one each of an aspartic and glutamic acid. Finally, the Total Bound column shows the total number of bound calcium ions, and the total number of calcium ions bound along the main electrostatic aspartic acid-rich stripe on the top beta sheet layer of bsf (in brackets). We analyzed the final frame of the MD simulations to count the number of bound ions.

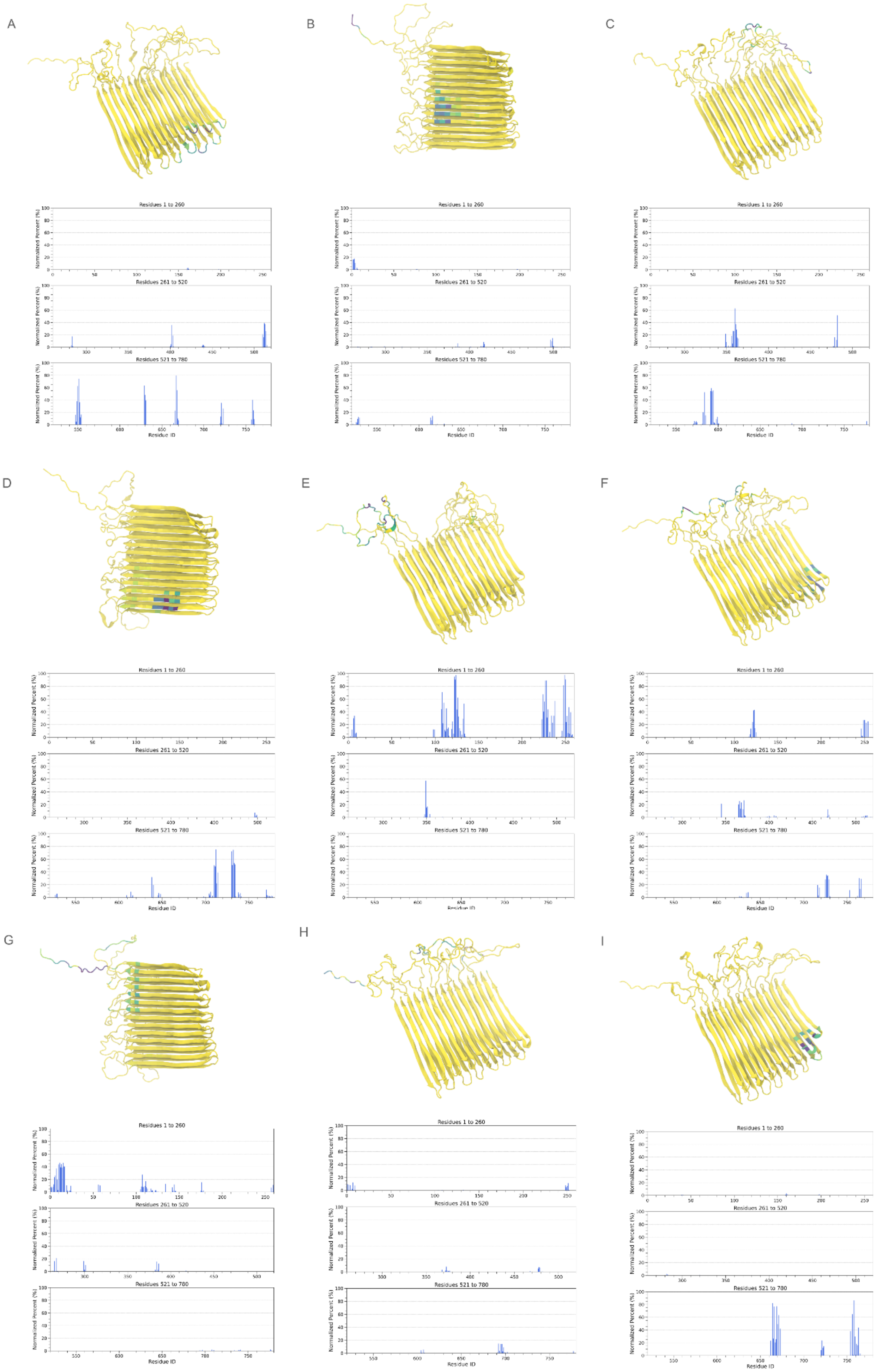


**Figure S5.** Structural mapping of bsf from the chitin binding simulations colored by the normalized contact frequency of each residue within chitin (within 3.0 angstroms). The adjacent plots quantify the normalized contact time per bsf residue. Contact frequencies are calculated as the fraction of simulation frames that exhibited contact relative to the total trajectory frames following the initial bsf-chitin binding event within a given simulation. The panels correspond to the individual simulations as (A) run 1, (B) run 3, (C) run 4, (D), run 5, (E) run 6, (F) run 7, (G) run 8, (H) run 9, and I (run 10). Data for run 2 is presented in the main manuscript figure 3.

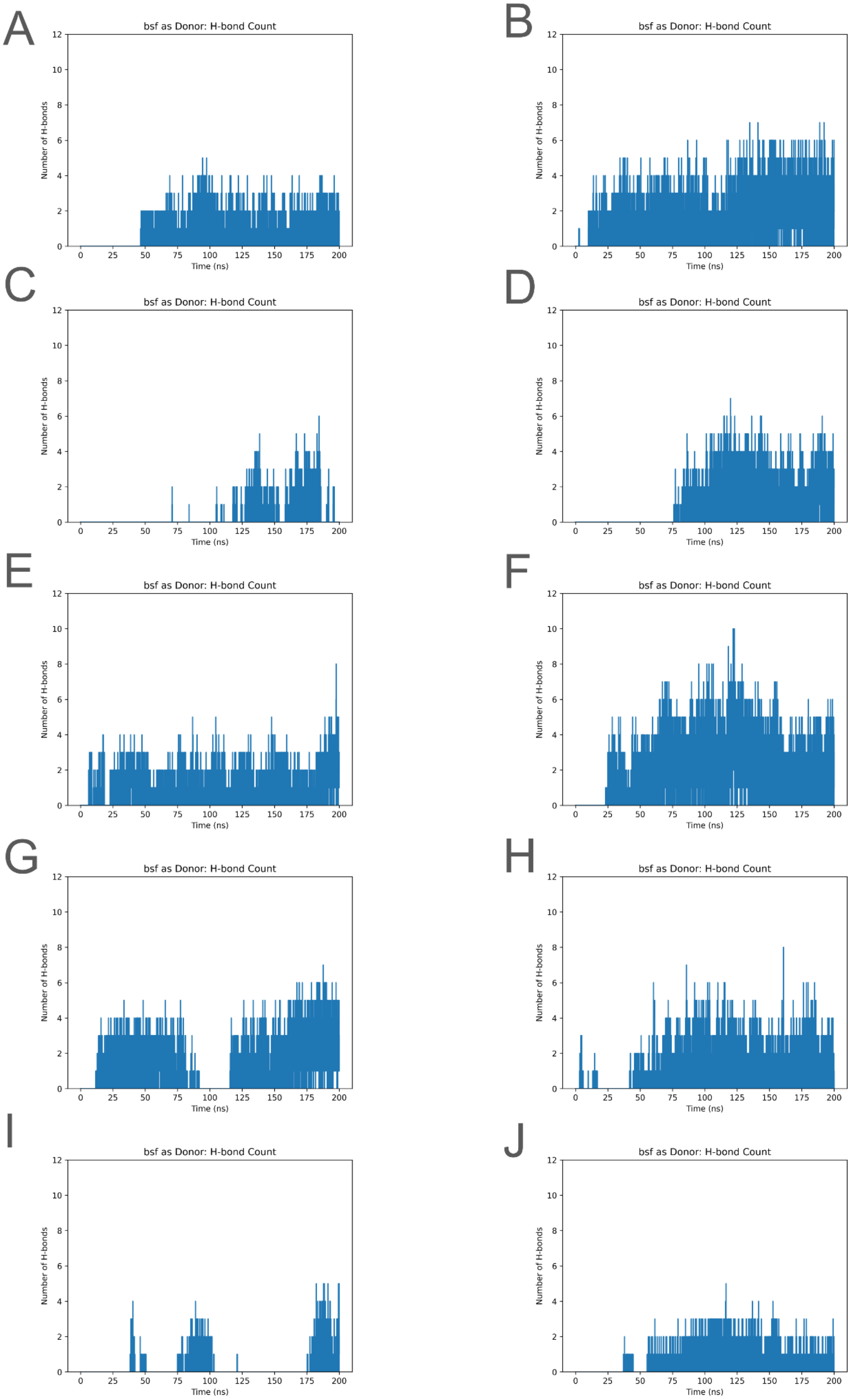


**Figure S6**. Number of hydrogen bonds formed over time between bsf and chitin when the protein is acting as the hydrogen bond donor for each of the ten individual simulations (runs 1-10 correspond to panels A-J, respectively)

Hydrogen bonds were defined as being present when the donor/acceptor distance is 3.0 angstroms or less, and the donor/acceptor angle is less than 20 degrees and were calculated using VMD Hbonds plugin.

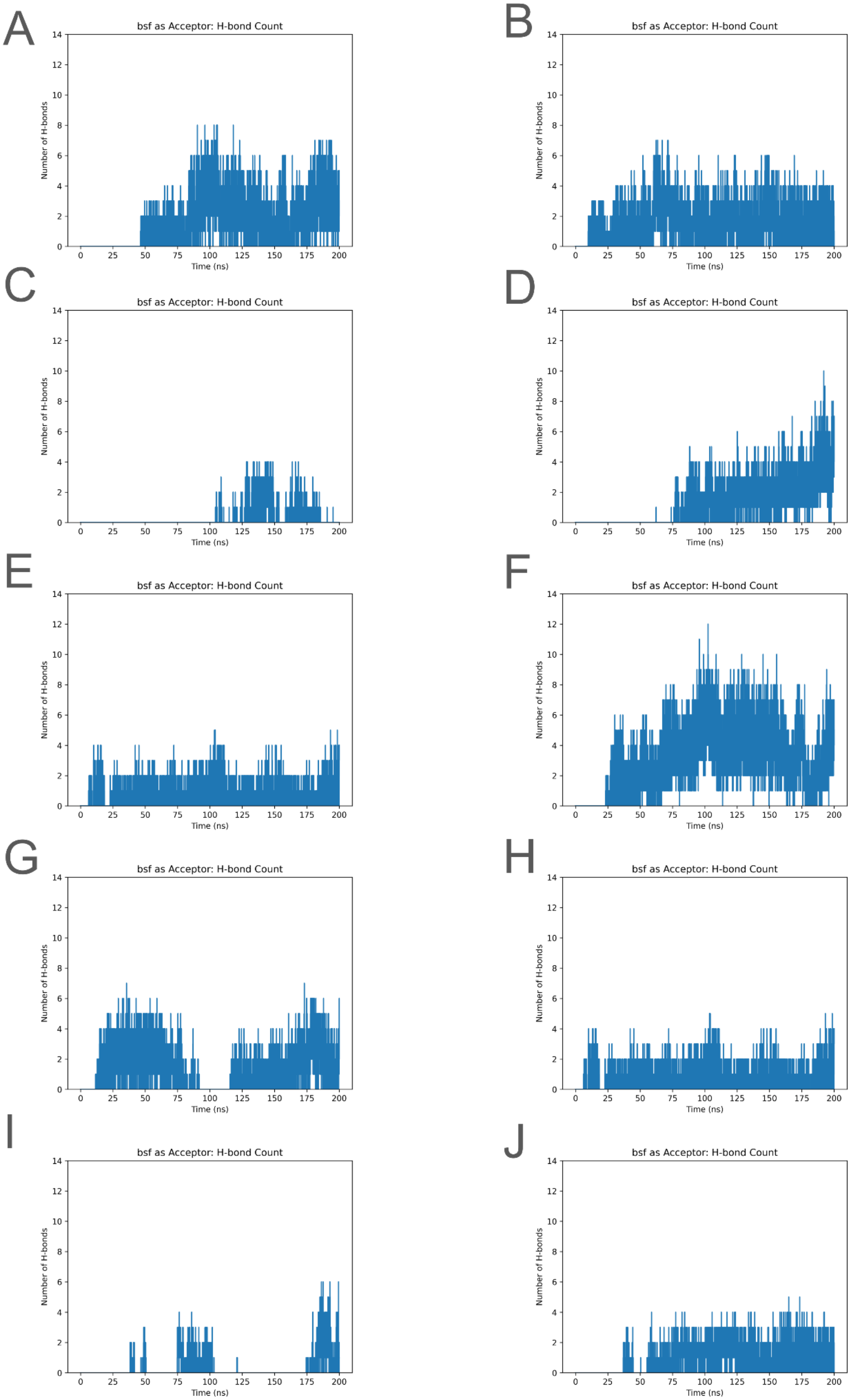


**Figure S7**. Number of hydrogen bonds formed over time between bsf and chitin when the protein is acting as the hydrogen bond acceptor for each of the ten individual simulations (runs 1-10 correspond to panels A-J, respectively).

Hydrogen bonds were defined as being present when the donor/acceptor distance is 3.0 angstroms or less, and the donor/acceptor angle is less than 20 degrees and were calculated using VMD Hbonds plugin.

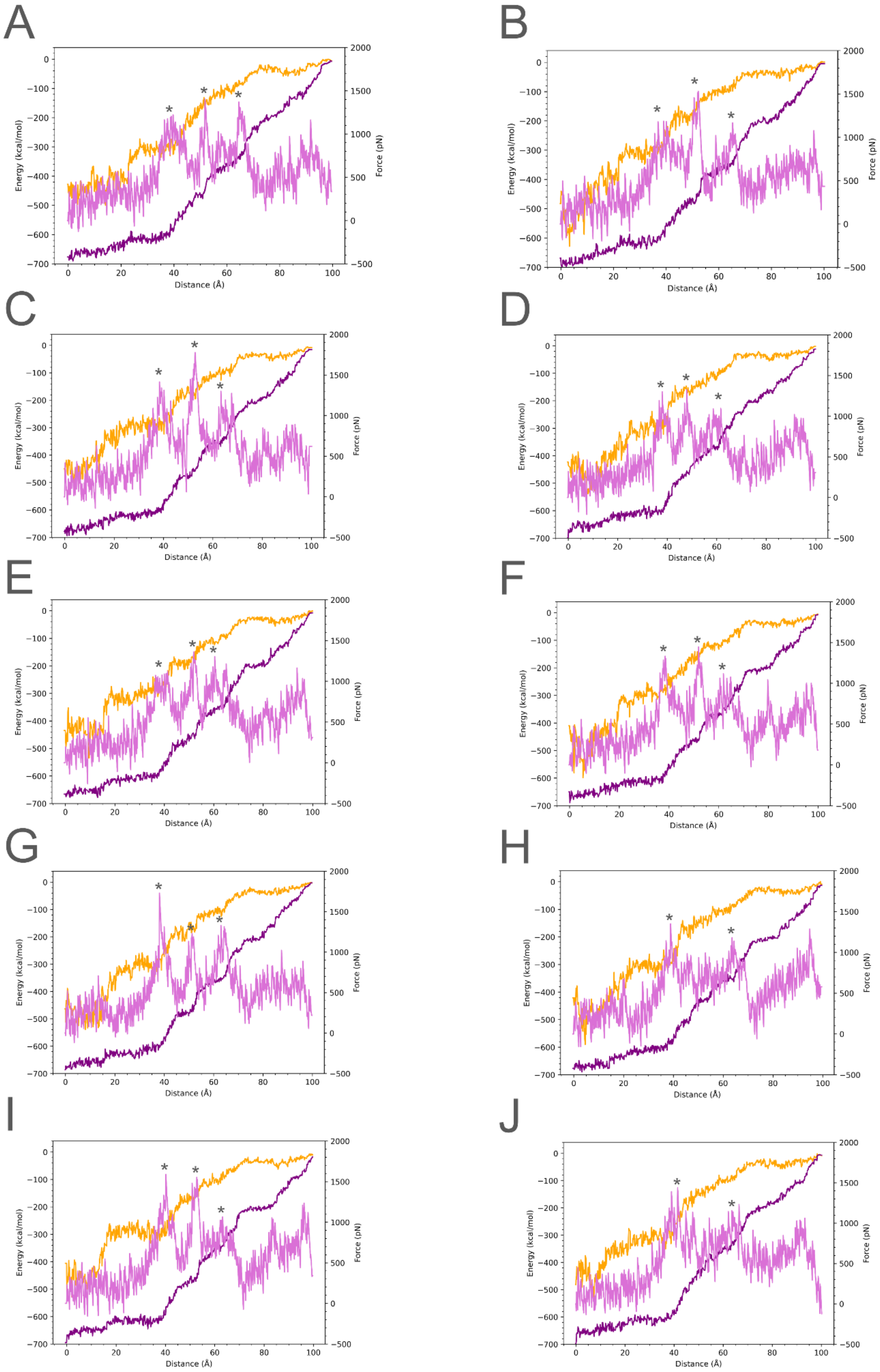

A
Energy (kcal/mol)
0 −100 −200 −300 −400 −500 −600 −700
Force (pN)
2000 1500 1000 500 0 −500
Distance (Å)
0 20 40 60 80 100
* * *
B
Energy (kcal/mol)
0 −100 −200 −300 −400 −500 −600 −700
Force (pN)
2000 1500 1000 500 0 −500
Distance (Å)
0 20 40 60 80 100
* * *
C
Energy (kcal/mol)
0 −100 −200 −300 −400 −500 −600 −700
Force (pN)
2000 1500 1000 500 0 −500
Distance (Å)
0 20 40 60 80 100
* * *
D
Energy (kcal/mol)
0 −100 −200 −300 −400 −500 −600 −700
Force (pN)
2000 1500 1000 500 0 −500
Distance (Å)
0 20 40 60 80 100
* * *
E
Energy (kcal/mol)
0 −100 −200 −300 −400 −500 −600 −700
Force (pN)
2000 1500 1000 500 0 −500
Distance (Å)
0 20 40 60 80 100
* * *
F
Energy (kcal/mol)
0 −100 −200 −300 −400 −500 −600 −700
Force (pN)
2000 1500 1000 500 0 −500
Distance (Å)
0 20 40 60 80 100
* * *
G
Energy (kcal/mol)
0 −100 −200 −300 −400 −500 −600 −700
Force (pN)
2000 1500 1000 500 0 −500
Distance (Å)
0 20 40 60 80 100
* * *
H
Energy (kcal/mol)
0 −100 −200 −300 −400 −500 −600 −700
Force (pN)
2000 1500 1000 500 0 −500
Distance (Å)
0 20 40 60 80 100
* *
I
Energy (kcal/mol)
0 −100 −200 −300 −400 −500 −600 −700
Force (pN)
2000 1500 1000 500 0 −500
Distance (Å)
0 20 40 60 80 100
* * *
J
Energy (kcal/mol)
0 −100 −200 −300 −400 −500 −600 −700
Force (pN)
2000 1500 1000 500 0 −500
Distance (Å)
0 20 40 60 80 100
* *

**Figure S8.** Force and interaction energy profiles for each of the ten steered MD simulations plotted as a function of the pulling distance. The applied force for pulling apart the bsf protein is shown in light pink. The force curve is overlaid with the van der Waals (dark magenta) and electrostatic (orange) interaction energies, which are calculated between the atoms of the upper and lower beta sheets using the cpptraj lie function. The asterisks on each panel mark distinct force peaks along the steered MD pathway explored.

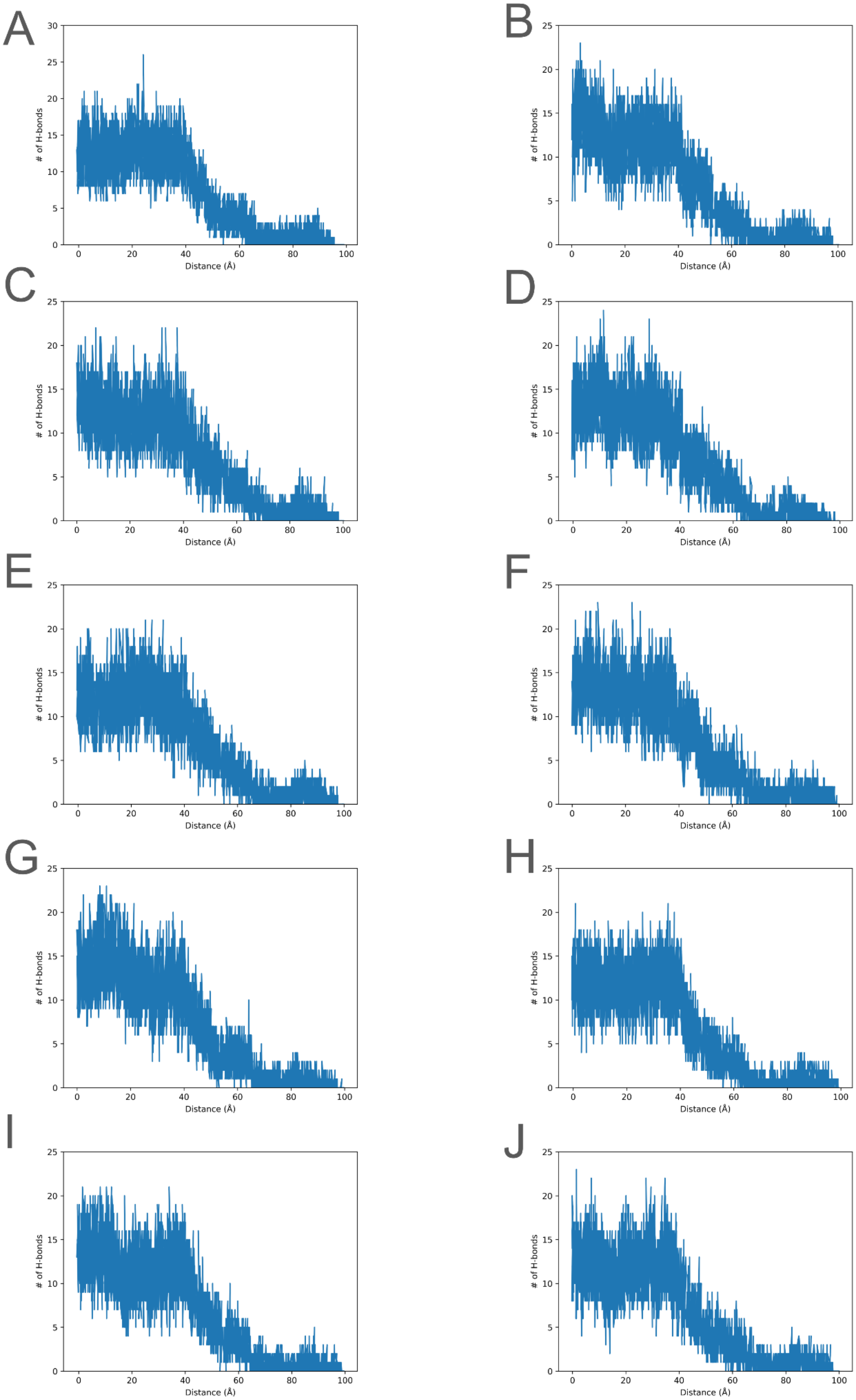



**Figure S9.** Intramolecular hydrogen bond count as a function of the pulling distance. The VMD hbonds plugin was used to calculate the hydrogen bonds for each of the ten steered MD trajectories. The hydrogen bonds were measured between amino acids of the top and bottom beta sheet layers of the bsf protein.

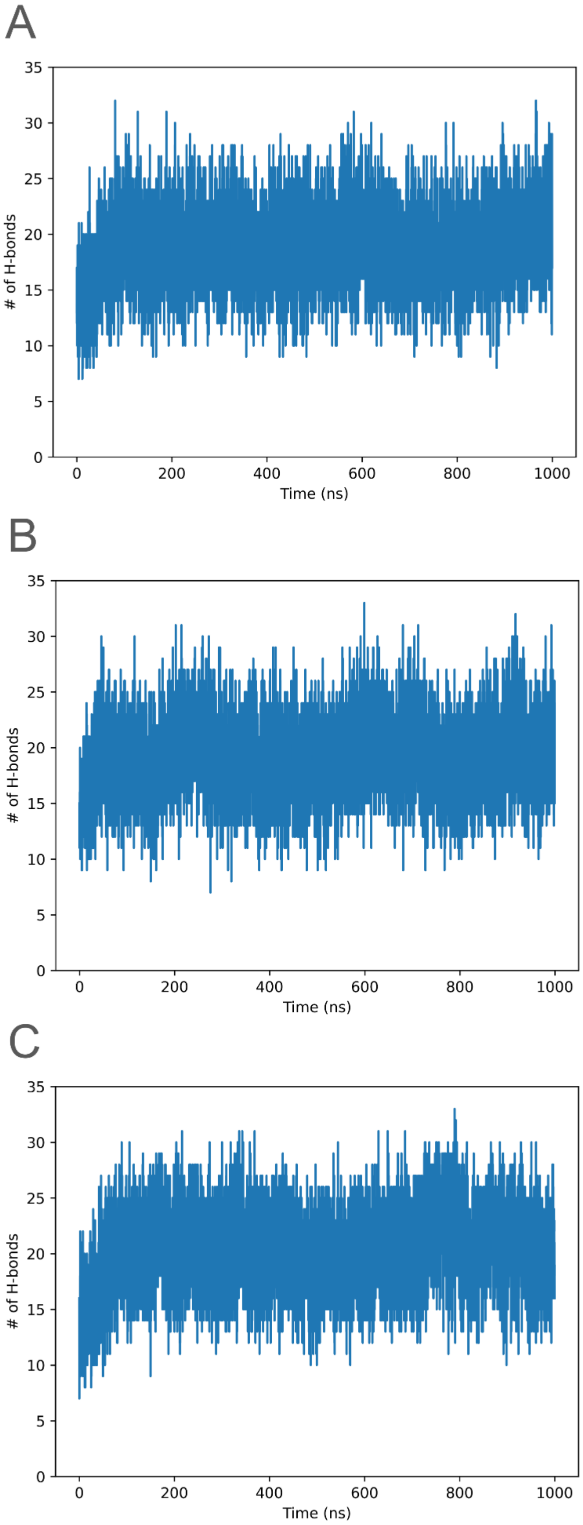


**Figure S10.** Number of hydrogen bonds formed over time in a production stage between the beta sheet region of the protein used as a baseline for hydrogen-bond fluctuation across three unperturbed equilibrium trajectories (runs 1-3

correspond to panels A-C, respectively). Hydrogen bonds were defined as being present when the distance is 3.0 angstroms or less, and the angle is less than 20 degrees and were calculated using VMD Hbonds plugin.

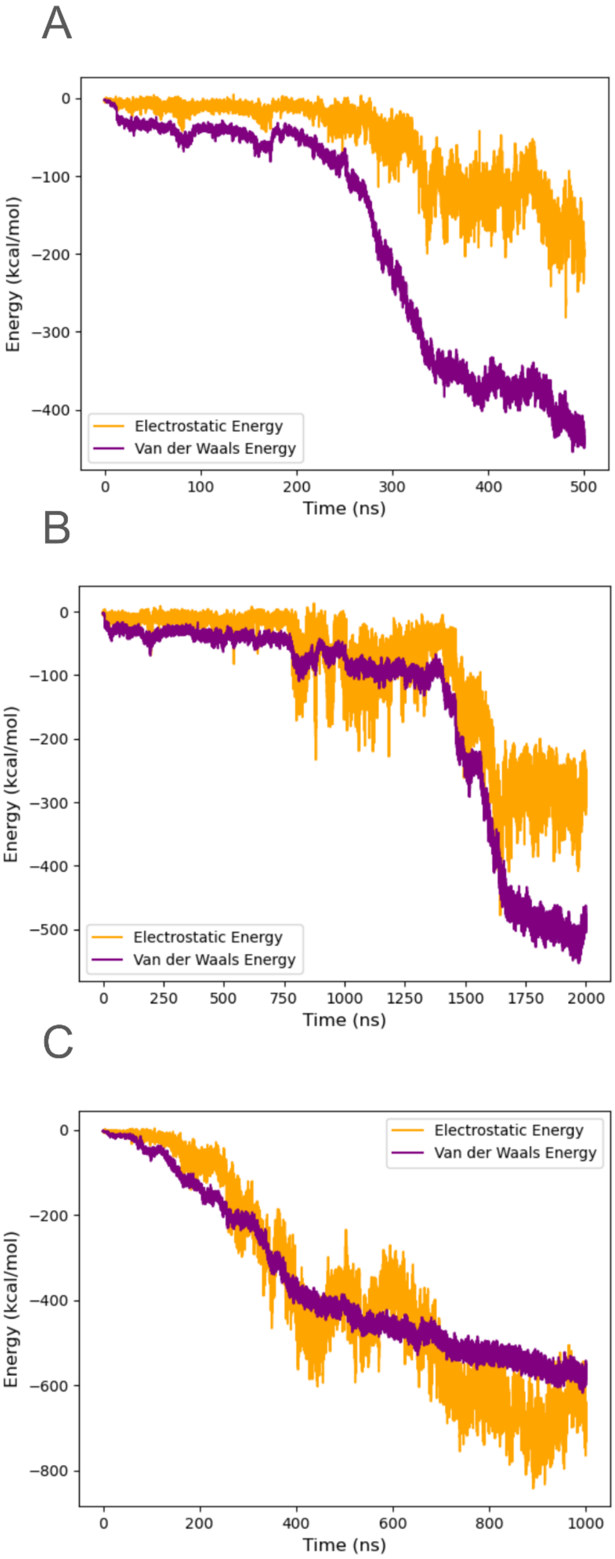


**Figure S11.** Force and interaction energy profiles for three of the four reform MD simulations plotted as a function of the pulling distance. The panels correspond to the individual simulations as (A) run 1, (B) run 3, and (C) run 4. The force curve is overlaid with the van der Waals (dark magenta) and electrostatic (orange) interaction energies, which are calculated between the atoms of the upper and lower beta sheets using the cpptraj lie function. The data for run 2 is presented in the main manuscript in Figure 5B.

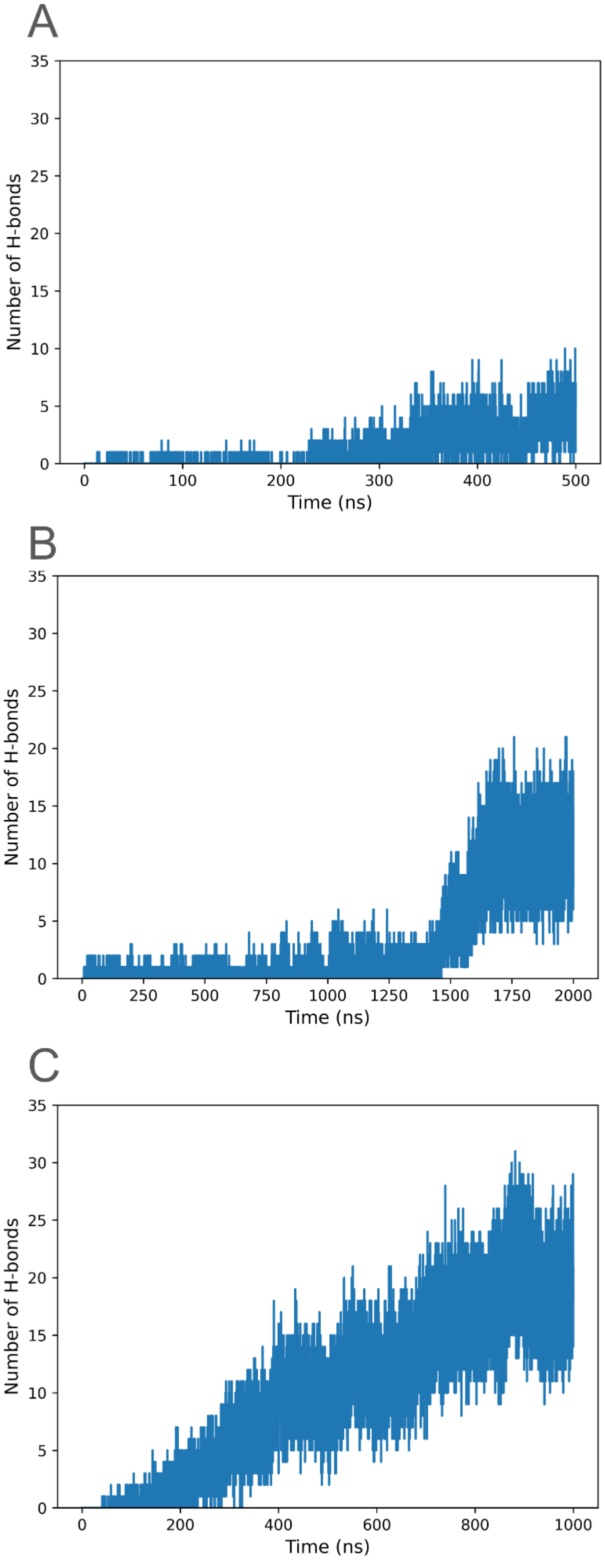


**Figure S12.** Recovery of the intramolecular hydrogen bonds between residues of the upper and lower beta sheets over various timescales during the structural relaxation process after steered molecular dynamics. Number of hydrogen bonds formed between bsf beta sheet layers over time in a production stage after pulling the bsf beta sheet layers apart and then removing the force and allowing the regions to spontaneously come back together under equilibrium conditions. The panels correspond to the individual simulations as (A) run 1, (B) run 3, and (C) run 4. Hydrogen bonds were defined as being present when the hydrogen bond donor/acceptor distance is 3.0 angstroms or less, and the angle is less than 20 degrees and were calculated using VMD Hbonds plugin.

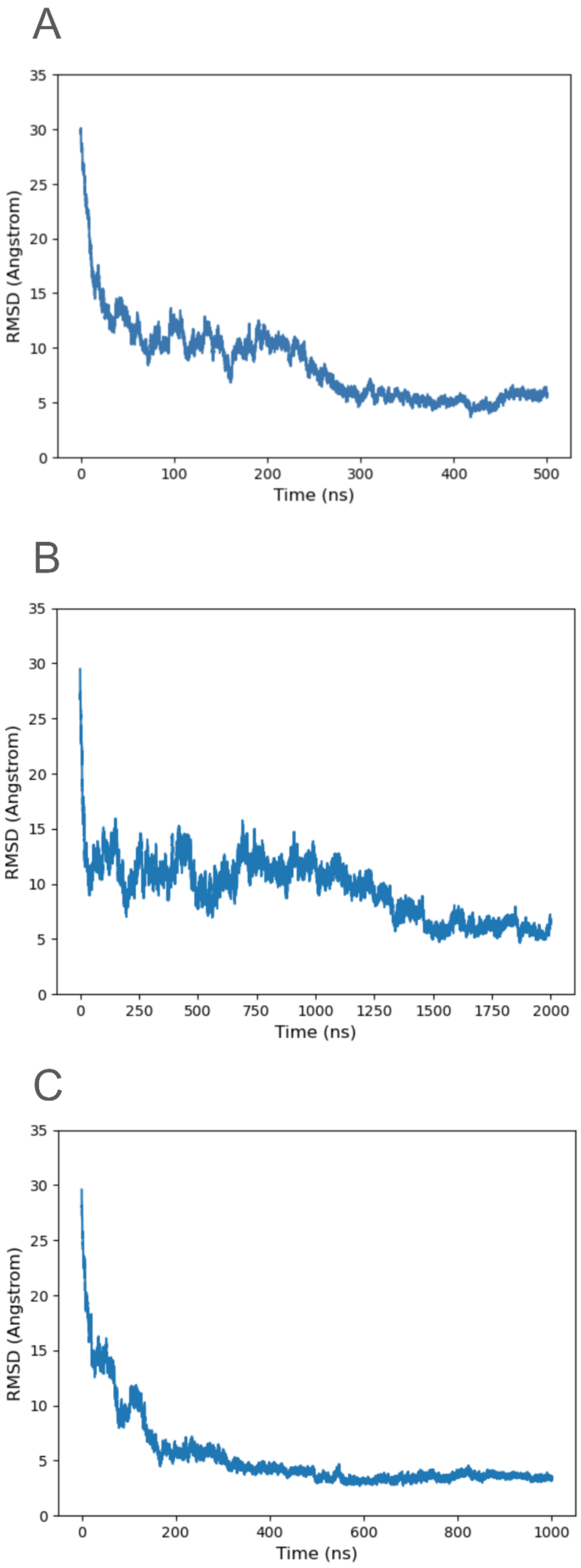


**Figure S13.** RMSD over time is calculated for the simulations in which bsf is allowed to freely return towards its initial structural state after steered MD simulations. The RMSD is calculated relative to the unperturbed pre-pulling bsf structure. RMSD is calculated based on the alpha carbons of the amino acids in the beta strands of the upper and lower layers of the bsf protein. Pytraj was used to calculate the RMSD profiles. The panels correspond to the individual simulations as (A) run 1, (B) run 3, and (C) run 4. The data for run 2 is presented in Figure 5D of the main manuscript.

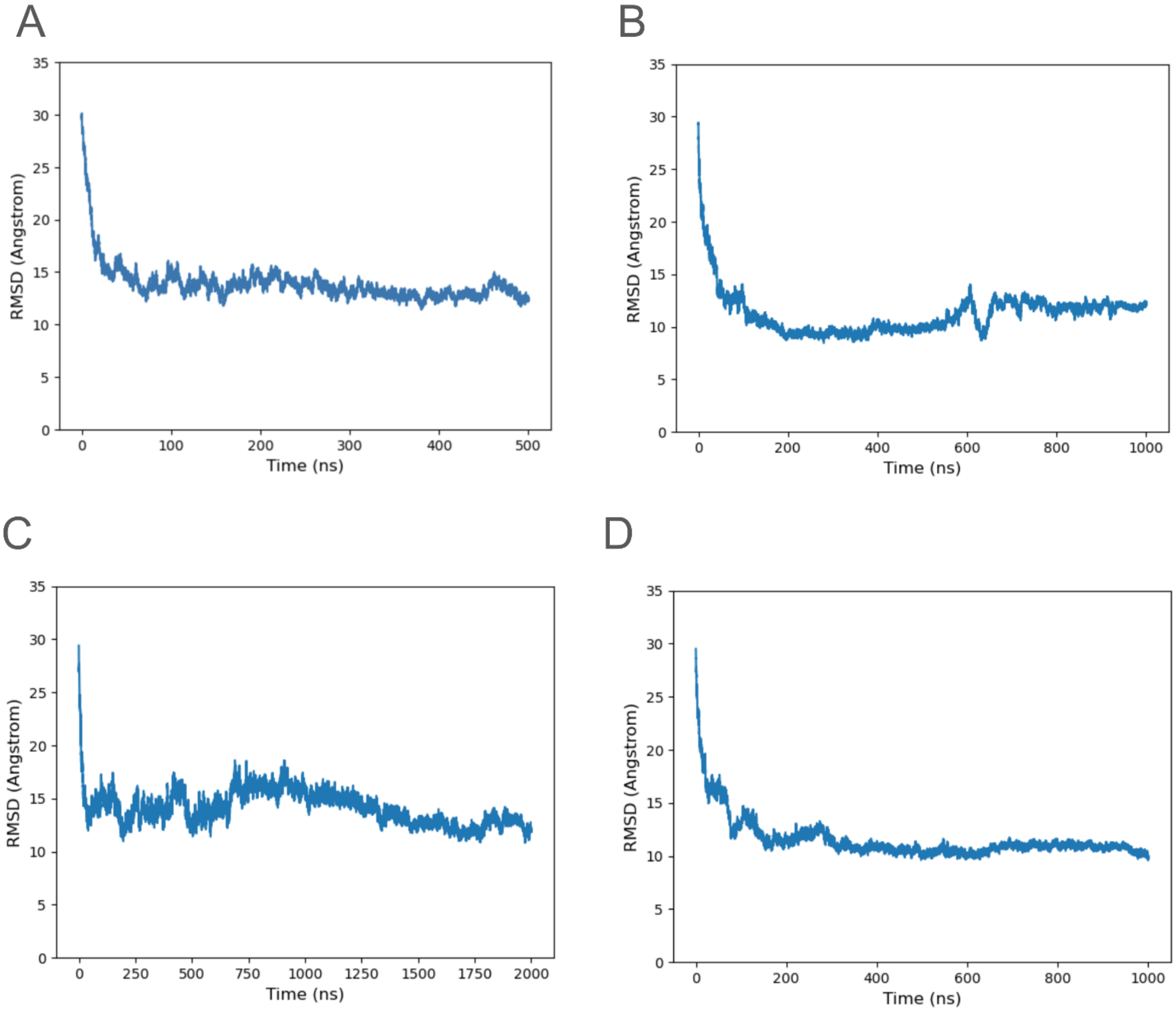


**Figure S14.** RMSD over time is calculated for the simulations in which bsf is allowed to freely return towards its initial structural state after steered MD simulations. The RMSD is calculated relative to the unperturbed pre-pulling bsf structure. RMSD is calculated based on the alpha carbons of the amino acids in the entire bsf structure, including the disordered linkers. Pytraj was used to calculate the RMSD profiles. The panels correspond to the individual simulations as runs 1-4 correspond to panels A-D, respectively.
